# Virus DHIV-1 and *Haloferax* provirus Halfvol2 are related and define a (pro)virus group with at least 26 members

**DOI:** 10.64898/2026.12.01.770582

**Authors:** Mike Dyall-Smith, Friedhelm Pfeiffer

**Affiliations:** Computational Systems Biochemistry, Max-Planck-Institute of Biochemistry, 82152 Martinsried, Germany

**Keywords:** halovirus, archaea, halobacteria, virus, *Ertavirus danakilense*

## Abstract

**Background:** Halfvol2 was described as novel provirus of *Haloferax volcanii* in 2021, at which time only four related proviruses were detected. We aimed to recover more examples of this group, improve their annotation, and gain insights into their diversity, host species, protein functions, and relationships to other viruses.

**Methods:** Proviruses were identified and compared using BLAST and MAFFT. Domains were identified with InterProScan and TMHMM. Structure predictions used AlphaFold 3.

**Results:** More than twenty additional proviruses were recovered from the sequence databases, with Halfvol2 belonging to a set of 14 close relatives found in hosts of the genus *Haloferax*, and an additional 12, more distantly related proviruses hosted in three haloarchaeal genera. Comparative analysis identified previously unannotated genes, improving the annotation of Halfvol2 to 34 genes, one being monocistronic, the others organized into four operons. Provirus capsid proteins and packaging ATPases are encoded in all close and distant proviruses. The phage attachment site (*attP*) of all proviruses was found to be embedded in a protein-coding gene that is split upon integration into the host chromosome. Surprisingly, the icosahedral virus DHIV-1 (identified in Ethiopia) encodes thirteen proteins (out of 29) that are similar in sequence and predicted structure to those of the proviruses, including the major capsid protein and packaging ATPase.

**Conclusions:** The Halfvol2-related group of proviruses has been expanded to at least 26 members, with an average length of 11.9 kb. They originate from species of three haloarchaeal genera (*Haloferax*, *Halogeometricum*, *Salinigranum*). A strong relationship with icosahedral virus DHIV-1 was detected.

## 1. Introduction

Halfvol2 is a 12.3 kb provirus of *Haloferax volcanii*, integrated at a tRNA-Ala gene on the main chromosome. It was unexpectedly discovered as a circular dsDNA contaminant in preparations of *Haloferax* virus HV2 (Dyall-Smith *et al*., 2021). It had not previously been recognized as a provirus because its predicted proteins were not similar to known viruses, and at that time database searches detected only four related proviruses in other *Haloferax* spp. (see Figs. 8 and S3 of (Dyall-Smith *et al*., 2021)). All shared a similar gene arrangement and integration site (tRNA-Ala), and while the morphology of this virus group could not be determined, precluding formal classification, the presence of multiple genes encoding transmembrane-domain proteins suggested a membrane-containing capsid of some kind. Among haloarchaeal viruses (haloviruses), two well-established groups have capsids with lipid membranes; the family *Pleolipoviridae*, consisting of pleomorphic virions with a flexible lipid envelope that encloses the viral genome (Liu *et al*., 2022; Alarcon-Schumacher *et al*., 2023), and the order *Halopanivirales* (families *Sphaerolipoviridae* and *Simuloviridae*), the members of which have icosahedral, tailless capsids and an internal lipid membrane (Demina *et al*., 2023).

Now, five years later, many more haloarchaeal genomes have been sequenced, from a wide diversity of environments, providing a greater opportunity to detect new members of this uncommon virus group. Protein structure prediction has also matured rapidly in this time, enabling structural relationships to be detected among capsid proteins of even distantly related viruses, greatly extending the ability to detect broad evolutionary groupings (Koonin *et al*., 2024). Direct recovery of viral genomes has also improved dramatically, as was amply demonstrated in a recent study of hypersaline waters in the Danakil Depression, Ethiopia, where Zhou and colleagues discovered numerous novel haloviruses, including the 13.5 kb circular dsDNA genome of DHIV-1 (Danakil Halobacteriales icosahedral virus 1) (International Committee on Taxonomy of Viruses, 2025; Zhou *et al*., 2025). By a careful analysis of the major capsid protein (MCP) of DHIV-1, the authors found it was related in structure to one of the two single jelly-roll (SJR) MCPs of viruses within the order *Halopanivirales*. While this evidence was persuasive enough to describe DHIV-1 as an icosahedral, tailless halovirus, the differences in viral proteome, genome length, and the correspondence of only one of the two MCPs made it necessary to classify DHIV-1 into a new virus family (*Halicoviridae*) and order (*Salinicovirales*) (Zhou *et al*., 2025), with the species name *Ertavirus danakilense*. That study not only highlighted the powerful new tools available for virus discovery and analysis (Dyall-Smith, 2025), but also provided the sequence of DHIV-1, which proved highly relevant in the analysis of Halfvol2 and related proviruses.

In the current study, an additional 21 Halfvol2-like proviruses were recovered from the sequence databases, and a total of 26 could be compared to determine core and supplementary genes, genetic diversity and host range. Comparative analysis improved provirus annotation, particularly for small genes, and confirmed that all members carry an *attP*-traversing protein-coding gene that is split in the provirus state. We show that Halfvol2 belongs to a set of 14 highly related proviruses found in various species of the genus *Haloferax*, and these are in turn distantly related to a set of 12 proviruses that occur not only in species of *Haloferax* but also in the genera *Halogeometricum* and *Salinigranum*. Surprisingly, the predicted protein structures of their MCPs were found to be closely similar to the MCP of DHIV-1, isolated from the Danakil Depression, revealing an unsuspected relationship between otherwise disparate virus groups.

## 2. Materials and Methods

### 2.1 Extraction of provirus genomes

Halfvol2 was extracted from a local, manually curated copy of the *Hfx. volcanii* genome (GenBank: CP001956), as described in previous reports (Dyall-Smith *et al*., 2021; Di Cianni *et al*., 2025). All other proviruses (except Halfvol8) were extracted from GenBank contigs (see Table 1 for accessions and regions). Halfvol8 was assembled from three overlapping GenBank contigs (for details see Suppl. Text S1).

**Table 1.**
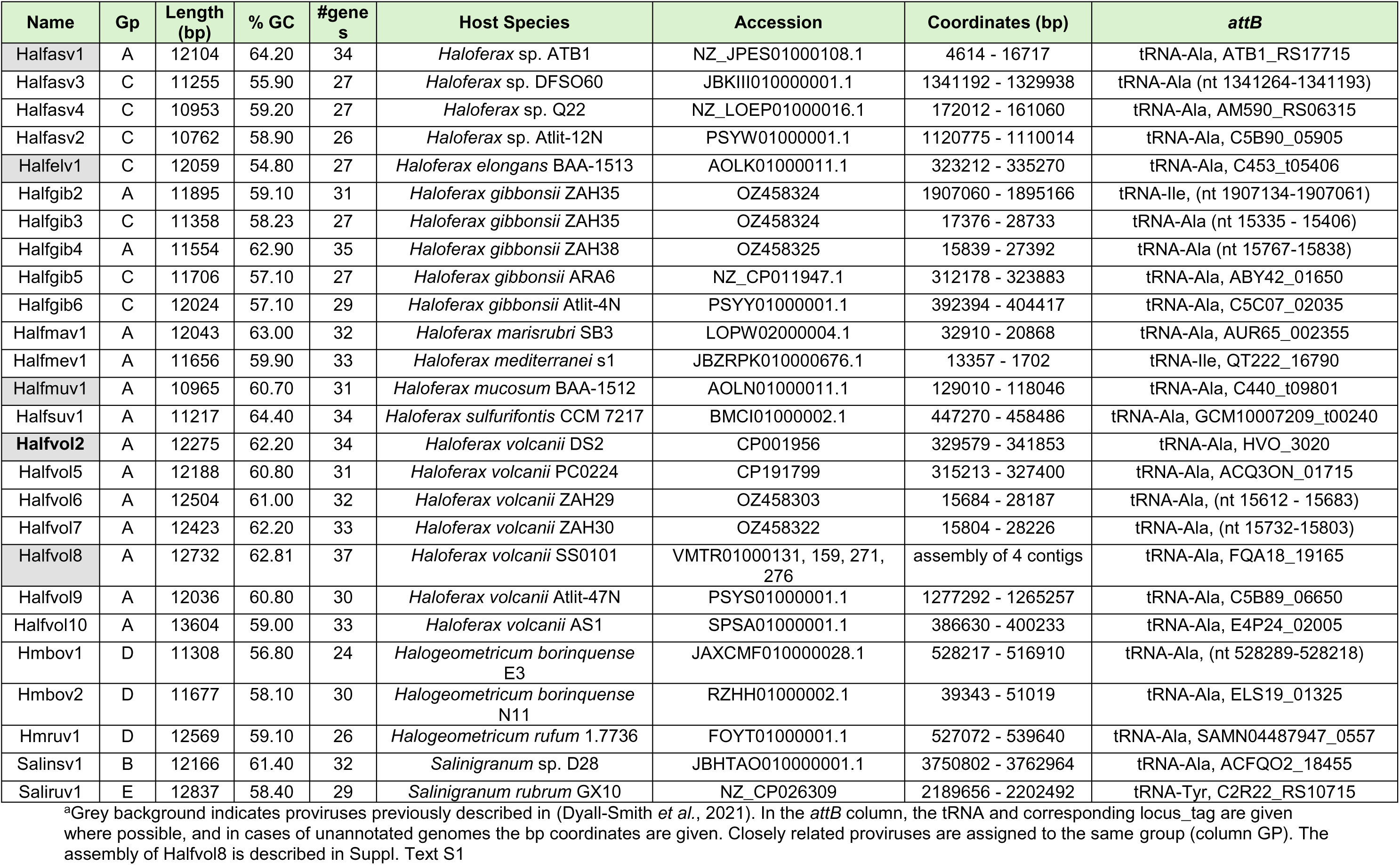
General properties of Halfvol2-related proviruses^a^.

| **Name** | **Gp** | **Length (bp)** | **% GC** | **#genes** | **Host Species** | **Accession** | **Coordinates (bp)** | ***attB*** |
|---|---|---|---|---|---|---|---|---|
| Halfasv1 | A | 12104 | 64.20 | 34 | *Haloferax* sp. ATB1 | NZ_JPES01000108.1 | 4614 - 16717 | tRNA-Ala, ATB1_RS17715 |
| Halfasv3 | C | 11255 | 55.90 | 27 | *Haloferax* sp. DFSO60 | JBKIII010000001.1 | 1341192 - 1329938 | tRNA-Ala (nt 1341264-1341193) |
| Halfasv4 | C | 10953 | 59.20 | 27 | *Haloferax* sp. Q22 | NZ_LOEP01000016.1 | 172012 - 161060 | tRNA-Ala, AM590_RS06315 |
| Halfasv2 | C | 10762 | 58.90 | 26 | *Haloferax* sp. Atlit-12N | PSYW01000001.1 | 1120775 - 1110014 | tRNA-Ala, C5B90_05905 |
| Halfelv1 | C | 12059 | 54.80 | 27 | *Haloferax elongans* BAA-1513 | AOLK01000011.1 | 323212 - 335270 | tRNA-Ala, C453_t05406 |
| Halfgib2 | A | 11895 | 59.10 | 31 | *Haloferax gibbonsii* ZAH35 | OZ458324 | 1907060 - 1895166 | tRNA-Ile, (nt 1907134-1907061) |
| Halfgib3 | C | 11358 | 58.23 | 27 | *Haloferax gibbonsii* ZAH35 | OZ458324 | 17376 - 28733 | tRNA-Ala (nt 15335 - 15406) |
| Halfgib4 | A | 11554 | 62.90 | 35 | *Haloferax gibbonsii* ZAH38 | OZ458325 | 15839 - 27392 | tRNA-Ala (nt 15767-15838) |
| Halfgib5 | C | 11706 | 57.10 | 27 | *Haloferax gibbonsii* ARA6 | NZ_CP011947.1 | 312178 - 323883 | tRNA-Ala, ABY42_01650 |
| Halfgib6 | C | 12024 | 57.10 | 29 | *Haloferax gibbonsii* Atlit-4N | PSYY01000001.1 | 392394 - 404417 | tRNA-Ala, C5C07_02035 |
| Halfmav1 | A | 12043 | 63.00 | 32 | *Haloferax marisrubri* SB3 | LOPW02000004.1 | 32910 - 20868 | tRNA-Ala, AUR65_002355 |
| Halfmev1 | A | 11656 | 59.90 | 33 | *Haloferax mediterranei* s1 | JBZRPK010000676.1 | 13357 - 1702 | tRNA-Ile, QT222_16790 |
| Halfmuv1 | A | 10965 | 60.70 | 31 | *Haloferax mucosum* BAA-1512 | AOLN01000011.1 | 129010 - 118046 | tRNA-Ala, C440_t09801 |
| Halfsuv1 | A | 11217 | 64.40 | 34 | *Haloferax sulfurifontis* CCM 7217 | BMCI01000002.1 | 447270 - 458486 | tRNA-Ala, GCM10007209_t00240 |
| **Halfvol2** | A | 12275 | 62.20 | 34 | *Haloferax volcanii* DS2 | CP001956 | 329579 - 341853 | tRNA-Ala, HVO_3020 |
| Halfvol5 | A | 12188 | 60.80 | 31 | *Haloferax volcanii* PC0224 | CP191799 | 315213 - 327400 | tRNA-Ala, ACQ3ON_01715 |
| Halfvol6 | A | 12504 | 61.00 | 32 | *Haloferax volcanii* ZAH29 | OZ458303 | 15684 - 28187 | tRNA-Ala, (nt 15612 - 15683) |
| Halfvol7 | A | 12423 | 62.20 | 33 | *Haloferax volcanii* ZAH30 | OZ458322 | 15804 - 28226 | tRNA-Ala, (nt 15732-15803) |
| Halfvol8 | A | 12732 | 62.81 | 37 | *Haloferax volcanii* SS0101 | VMTR01000131, 159, 271, 276 | assembly of 4 contigs | tRNA-Ala, FQA18_19165 |
| Halfvol9 | A | 12036 | 60.80 | 30 | *Haloferax volcanii* Atlit-47N | PSYS01000001.1 | 1277292 - 1265257 | tRNA-Ala, C5B89_06650 |
| Halfvol10 | A | 13604 | 59.00 | 33 | *Haloferax volcanii* AS1 | SPSA01000001.1 | 386630 - 400233 | tRNA-Ala, E4P24_02005 |
| Hmbov1 | D | 11308 | 56.80 | 24 | *Halogeometricum borinquense* E3 | JAXCMF010000028.1 | 528217 - 516910 | tRNA-Ala, (nt 528289-528218) |
| Hmbov2 | D | 11677 | 58.10 | 30 | *Halogeometricum borinquense* N11 | RZHH01000002.1 | 39343 - 51019 | tRNA-Ala, ELS19_01325 |
| Hmruv1 | D | 12569 | 59.10 | 26 | *Halogeometricum rufum* 1.7736 | FOYT01000001.1 | 527072 - 539640 | tRNA-Ala, SAMN04487947_0557 |
| Salinsv1 | B | 12166 | 61.40 | 32 | *Salinigranum* sp. D28 | JBHTAO010000001.1 | 3750802 - 3762964 | tRNA-Ala, ACFQO2_18455 |
| Saliruv1 | E | 12837 | 58.40 | 29 | *Salinigranum rubrum* GX10 | NZ_CP026309 | 2189656 - 2202492 | tRNA-Tyr, C2R22_RS10715 |

<sup>a</sup>Grey background indicates proviruses previously described in (Dyall-Smith *et al.*, 2021). In the *attB* column, the tRNA and corresponding locus\_tag are given where possible, and in cases of unannotated genomes the bp coordinates are given. Closely related proviruses are assigned to the same group (column GP). The assembly of Halfvol8 is described in Suppl. Text S1

### 2.2 Bioinformatic tools and pipelines

Nucleotide and protein searches used the BLAST family of programs (Johnson *et al*., 2008). Geneious Prime (version 2026.1.4 from GraphPad Software, LLC / Dotmatics) (Kearse *et al*., 2012) was used for viewing, editing and aligning of nucleotide and protein sequences. RNA-seq reads were mapped to the Halfvol2 sequence within the Geneious Prime environment using the Geneious RNA assembler, and the alignment exported as a BAM file and viewed in IGV (Robinson *et al*., 2017). Protein structures were predicted using AlphaFold 3 (https://alphafoldserver.com) (Abramson *et al*., 2024) and viewed and aligned in the PyMOL Molecular Graphics System, version 3.1.6.1 (Schrödinger, LLC)

All-against-all protein structure comparisons used the DALI server (ekhidna2.biocenter.helsinki.fi/dali/) (Holm *et al*., 2023). Whole genome proteome tree analysis of viruses was performed with ViPTree (Nishimura *et al*., 2017) online at (www.genome.jp/viptree/). Complete viral genome similarities were calculated using the VIRIDIC server (rhea.icbm.uni-oldenburg.de/shiny/VIRIDIC01/) (Moraru *et al*., 2020). Comparative genome maps were produced using the clinker tool (Gilchrist and Chooi, 2021). Tetramer frequencies and Z-scores were calculated using the online oligo-frequency tool at http://gscompare.ehu.eus/tools/oligo_frequencies/index.php. Cumulative AT and GC skew plots used GraphDNA (Thomas et al., 2007). Transmembrane domains were predicted by TMHMM 2.0 (Krogh *et al*., 2001) and deepTMHMM (Hallgren *et al*., 2022). Protein domain searches were performed with InterProScan (Hunter *et al*., 2009; Blum *et al*., 2026). For profile searches, HMMER was used (Eddy, 2009; Eddy, 2011). The following databases were used: PHROG (https://phrogs.lmge.uca.fr; (Terzian *et al*., 2021); accessed September 2026) and ncbi_refseq_virus (https://ftp.ncbi.nlm.nih.gov/refseq/release/viral; (Goldfarb *et al*., 2025); accessed October 2026)). Multiple sequence alignments were computed with MAFFT (https://www.ebi.ac.uk/jdispatcher/msa/mafft) (Katoh and Standley, 2013; Madeira *et al*., 2024)). The archaeal proteome project ((Schulze *et al*., 2020), https://archaealproteomeproject.org) was queried for identification of proteins from Halfvol2 (accessed November 2026). It should be noted that the seven newly identified protein-coding genes have not yet been accessed by the arcPP pipeline.

### 2.3 Taxonomic analysis of strains containing proviruses

Host strains that had been classified to a genus but not to a species (‘sp.’) were subjected to TYGS analysis to determine if they belonged to an existing species (Meier-Kolthoff *et al*., 2022). The contigs for nine genomes were downloaded from NCBI and uploaded into the TYGS web server (tygs.dmsz.de; accessed September 2026).

## 3. Results

### 3.1 Identification of Halfvol2-like proviruses in haloarchaeal genomes

The Halfvol2 sequence was used to search haloarchaeal genome sequences in the NCBI database (www.ncbi.nlm.nih.gov) using BLASTn and BLASTp. This recovered ten new, closely related proviruses from various strains and species of *Haloferax*, and another 11 new proviruses that were less related to Halfvol2 and found in species of three genera: *Haloferax*, *Halogeometricum* and *Salinigranum*. Together with Halfvol2 and the four previously identified sequences (Dyall-Smith *et al*., 2021), this gave a total of 26 related proviruses (Table 1). All were found integrated at the 3’ end of a tRNA gene (*attB* site), which defined one end of the proviral genome. Twenty-three were integrated at tRNA-Ala(CGC), two used tRNA-Ile(GAT), and one used tRNA-Tyr(GTA). *Hfx. gibbonsii* ZAH35 carried two proviruses, one of which had integrated into tRNA-Ala and the other into tRNA-Ile. To locate the other end of each provirus, searches were made downstream for an identical repeat of the terminal sequence of the tRNA (*attP*, usually 13-14 bp in length). The unintegrated, circular forms of each virus genome were generated in silico, beginning at the first base after *attB* and ending at the last base of *attP*.

### 3.2 General properties of proviruses and assignment of short names

The general properties of all 26 provirus genomes are presented in Table 1, which lists their short names, lengths, %G+C, number of protein-coding genes, *attB* sites, host strains and the database accessions from where they were obtained. The average genome length is 11,918 bp (range 10,762-13,604), average %G+C is 59.9 (range 54.8-64.4), and the average number of genes is 30 (range 24-37). Whole genome sequence comparisons were performed using the VIRIDIC pipeline (see Methods) and the results are summarized in Figure 1. The similarity values reveal broad groupings, and these are labeled A-E at the right side of the figure. All but two proviruses fall into three groups (A, C and D) and the remaining two (Salinsv1 and Saliruv1) form distinct groups (B and E). Group A is the largest, with 14 members, and includes Halfvol2, and the second largest is Group C (7 members). All 21 members of groups A and C have hosts belonging to the genus *Haloferax*. The three members of group D are found in species of the genus *Halogeometricum*, and the single members of groups B and E are present in *Salinigranum* hosts. All 26 proviruses display <95% similarity to each other and represent distinct virus species, while nine have similarity values ≥ 70% (between one or two members) resulting in a total of 21 distinct genera. (Table 2).

**Figure 1.**
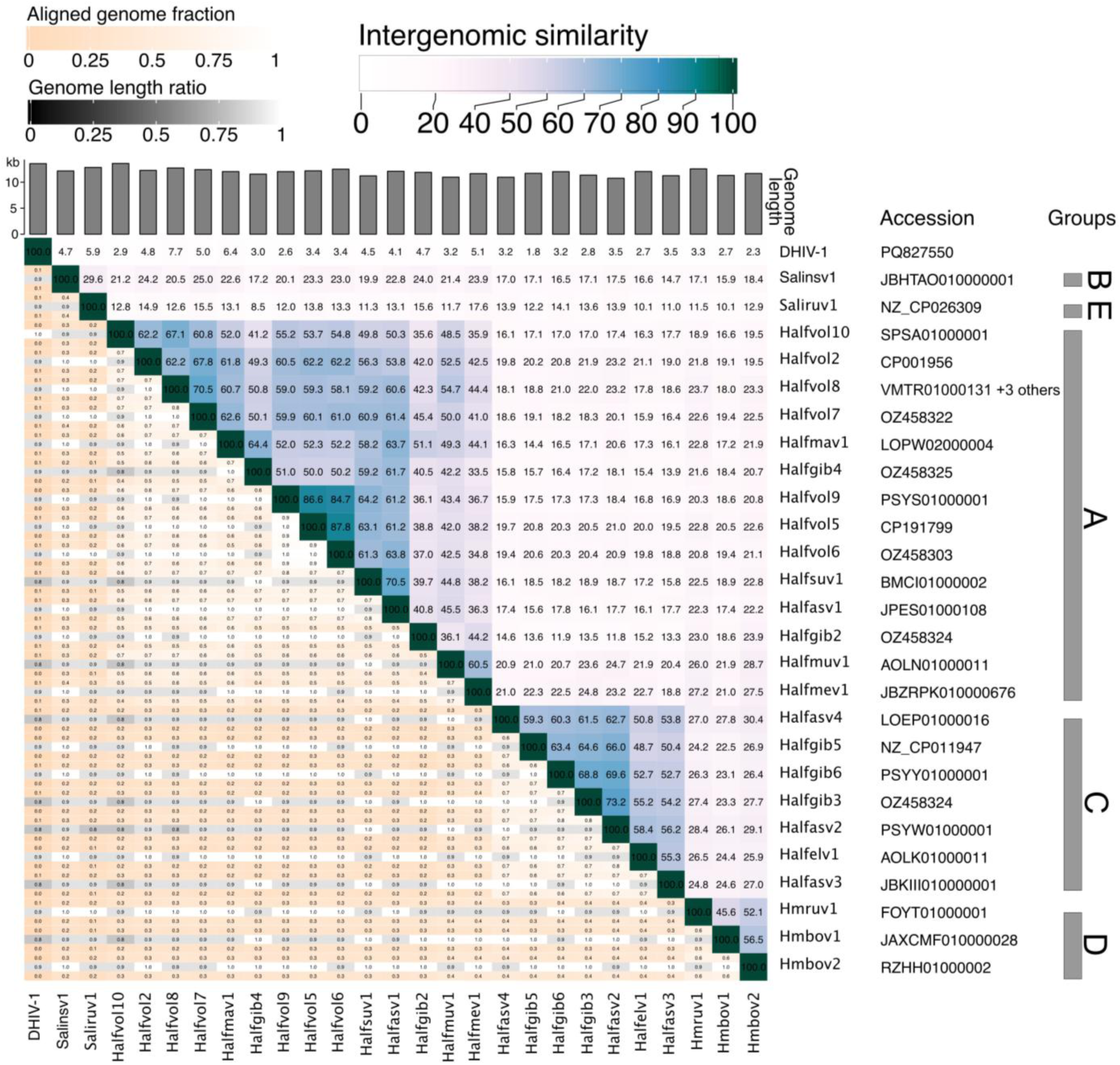
Heat map of genome similarity between proviruses using VIRIDIC. **Legend.** The genome sequences of all proviruses were compared using the VIRIDIC pipeline (Moraru et al., 2020) and the pairwise similarities are presented as an annotated heatmap. Provirus names are shown at the right and below the heatmap. At the right are also the genome accessions, and sequence groups (A-E). Only Halfvol5, Halfvol6, and Halfvol9 show strong pairwise similarity (85-88%). For the construction of Halfvol8, see Table 1 and Suppl. Text S1. The DHIV-1 genome (top line) was also included in the analysis and shows very low nucleotide similarity to the other viruses. All proviruses represent distinct species (<95% similarity), and most are also separate genera (Table 2).

**Table 2.** VIRIDIC grouping of provirus genomes into species and genera.

| **Virus<sup>a</sup>** | **species cluster** | **genus cluster** |
|---|---|---|
| Halfelv1 | 1 | 1 |
| Halfmuv1 | 2 | 2 |
| Halfsuv1 | 3 | 3 |
| Halfasv1 | 4 | 3 |
| Halfvol9 | 5 | 4 |
| Halfvol5 | 6 | 4 |
| Halfvol6 | 7 | 4 |
| Hmruv1 | 8 | 5 |
| Halfvol2 | 9 | 6 |
| Halfvol8 | 10 | 7 |
| Halfvol7 | 11 | 7 |
| Hmbov1 | 12 | 8 |
| Salinsv1 | 13 | 9 |
| Halfasv3 | 14 | 10 |
| Halfmev1 | 15 | 11 |
| Halfasv4 | 16 | 12 |
| Halfmav1 | 17 | 13 |
| Halfgib5 | 18 | 14 |
| Saliruv1 | 19 | 15 |
| Halfgib2 | 20 | 16 |
| Halfgib3 | 21 | 17 |
| Halfasv2 | 22 | 17 |
| Halfgib4 | 23 | 18 |
| Halfgib6 | 24 | 19 |
| Hmbov2 | 25 | 20 |
| Halfvol10 | 26 | 21 |

<sup>a</sup>The nucleotide sequences of proviruses were analysed by VIRIDIC to determine similarity values for species (≥95%) and genus (≥70%) level grouping. Taxa are numbered and shading highlights where the same genus has more than one species.

The whole proteome-based tree (ViPTree) shown in Figure 2 produced the same broad groupings as in Figure 1 and together indicate at least four novel provirus families. Figure 2 also shows that all proviruses are much more closely related to each other than to known groups of archaeal viruses with internal membranes and icosahedral capsids, such as SH1 (*Sphaerolipoviridae*) (Porter *et al*., 2005; Jaalinoja *et al*., 2008) or HJIV1 (*Simuloviridae*) (Liu *et al*., 2023)

**Figure 2.**
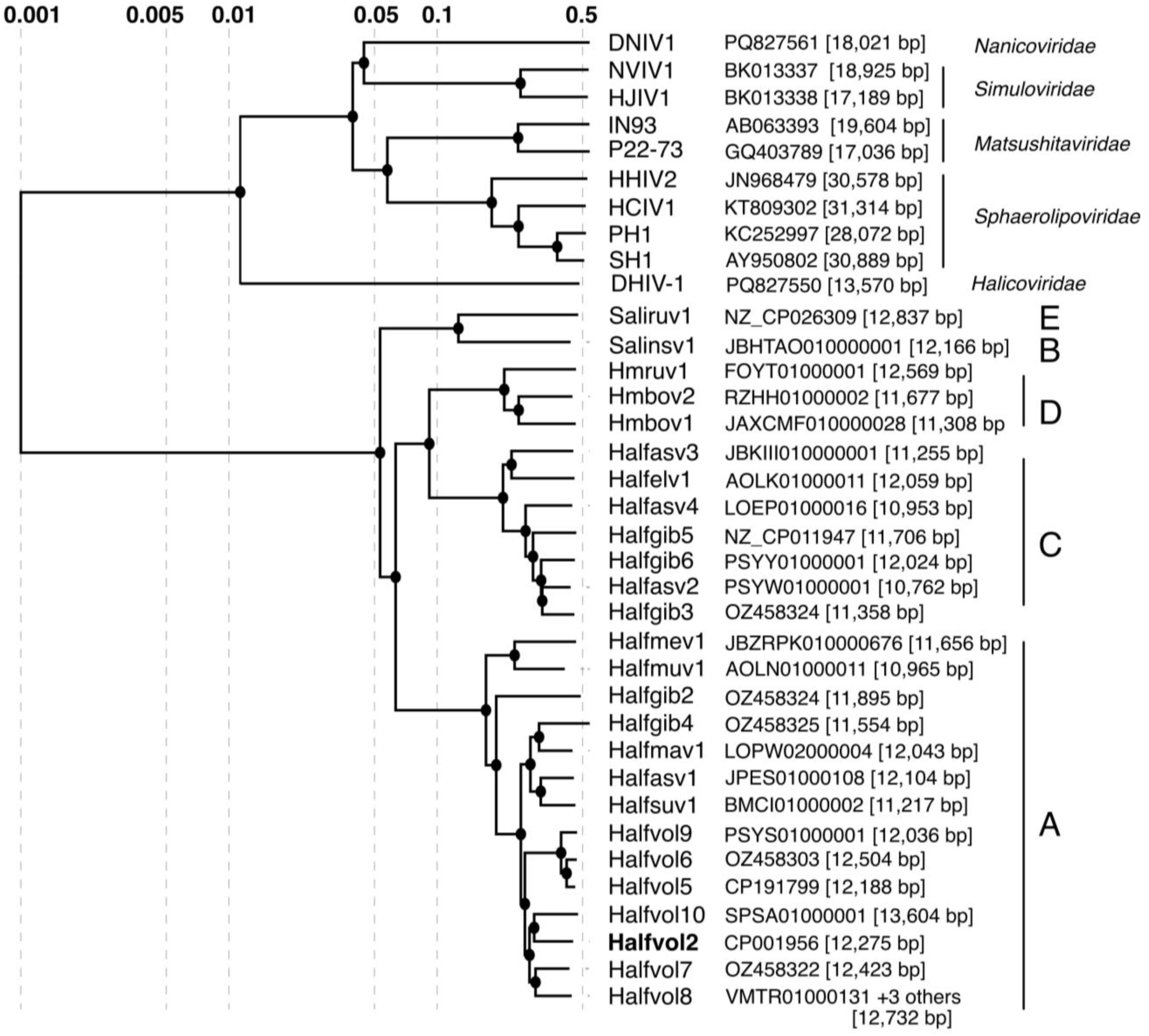
Whole proteome-based provirus tree using the ViPTree pipeline. **Legend**. Full proteome-based tree of Halfvol2-like proviruses using the ViPTree pipeline (https://www.genome.jp/viptree/). Representatives of tailless icosahedral haloviruses (*Sphaerolipoviridae, Matsushitaviridae, Simuloviridae* and *Nanicoviridae*) and DHIV-1 virus (*Halicoviridae*) have also been included. Viruses are indicated by short names on the right, along with nucleotide accessions and genome lengths, in bp. Provirus clades are labeled (A-E) at right edge. The tree is mid-point rooted. Branch lengths are logarithmically scaled ViPTree proteomic distances based on normalized genome-wide tBLASTx similarity scores.

Short names of new proviruses were formulated in a systematic way, largely based on the species name of the host, e.g. Halfmev1, derived from **<u>Hal</u>**o**f**erax **<u>me</u>**diterranei pro**<u>v</u>**irus **<u>1</u>**. Where proviruses had already been named in a host species (for example, Halfvol2 and Halfgib1 (Dyall-Smith *et al*., 2021)), new proviruses for those species were numbered consecutively, e.g. Halfvol5, Halfvol6, etc. At the start of the project, nine host strains had only been classified to the genus level, precluding the use of a species name to formulate a provirus name. Whole-genome taxonomic analyses via the TYGS server (Suppl. Table S1; for details see Suppl. Text S2) allowed four of these host strains to be assigned to existing species, and thus to assign species-based provirus names. These were Atlit-47N and AS1 (strains *of Hfx. volcanii*), Atlit-4N (a strain of *Hfx. gibbonsii*) and strain s1 (a strain of *Hfx. mediterranei*) (see Table 1). Four of the remaining five strains (ATB1, Atlit-12N, DFSO60 and Q22) belong to the genus *Haloferax* but could not be assigned to a species, and the remaining strain, DT28, belongs to the genus *Salinigranum* but not to a known species. Short names for these cases used an ’s’ to denote ’sp.’, e.g. Salinsv1, derived from **<u>Salin</u>**igranum **<u>s</u>**p. pro**<u>v</u>**irus **<u>1</u>**.

### 3.3 Improved annotation and comparison of provirus genomes

The annotation of all proviruses was improved using a combination of genome comparison and detailed ORF analysis (for details see Suppl. Text S3). The starting points for annotation varied between proviruses and included, (a) the manual curation of Halfvol2 (based on or associated with (Hartman *et al*., 2010; Pfeiffer and Oesterhelt, 2015; Babski *et al*., 2016; Gelsinger *et al*., 2020; Schulze *et al*., 2020; Pfeiffer and Dyall-Smith, 2021; Hadjeras *et al*., 2023)) (b) GenBank entries with their associated annotations, if available, and (c) gene assignments based on the ’annotate from’ tool within Geneious Prime (v. 2026.1.4). Next, all ORFs of Halfvol2 were used for BLASTp and tBLASTn searches (E-value ≤ 10^-4^) of all provirus proteins and translated genomes. This identified genes missed in the initial annotation, which were then added directly. Closely related ORFs (in the range of 50% sequence identity, or above) were not re-analyzed. All other ORFs (singlets or only distantly related) were subjected to the same type of analysis. Overall, this produced a consistent annotation across all 26 proviruses and provided the basis for the protein clustering and comparative analyses described in the next section.

As an example, the revised annotation of Halfvol2 has 34 protein-coding genes, ten more than the 24 genes originally described for *Hfx. volcanii* in 2010 (Hartman *et al*., 2010). Two were detected in 2015, one in 2023, and seven more were identified in the current study (see Suppl. Table S2). Five of the newly detected genes code for microproteins shorter than 70 aa (Suppl. Table S2). One of the novel proteins is encoded by a gene which traverses the *attP* site so that it is disrupted in the provirus state (the N-terminal part is HVO_0385B, the C-terminal part is HVO_0361A).

The gene maps of all proviruses (and DHIV-1, see below) are compared in Figure 3. The shading between homologous genes of different proviruses indicates protein sequence similarity, and color coding of annotated genes is based on the similarity of the encoded proteins. All viruses have two centrally located and outwardly facing operons; one with genes relating to capsid morphogenesis (operon 1), and the other with genes involved in genome packaging (operon 2). The genes of these operons are well conserved, and their good vertical alignment reflects the fundamental roles these genes play in virus production and release. A similar organization of outward facing operons for genome packaging and capsid morphogenesis is found in sphaerolipoviruses such as SH1 and HHIV-2 (Demina *et al*., 2017), and their most conserved genes are also those encoding capsid proteins and packaging ATPases (Demina *et al*., 2023). A more distant example of a similar arrangement is seen in the PL-6 family of plasmids (Dyall-Smith and Pfeiffer, 2018; Dyall-Smith and Pfeiffer, 2024), which have been proposed to represent satellites of haloarchaeal spindle-shaped viruses (Zhou *et al*., 2025).

**Figure 3.**
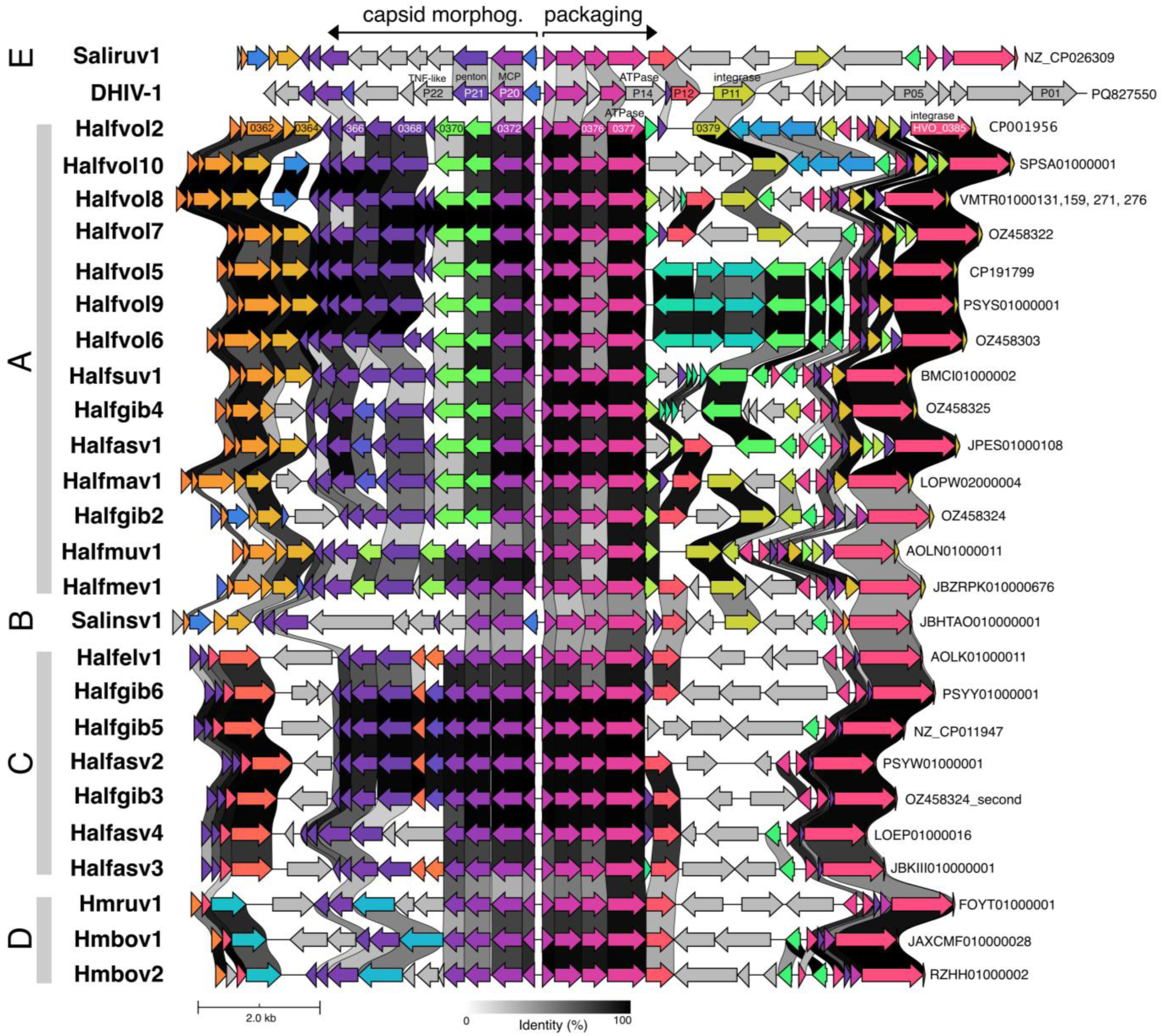
Comparison of provirus genomes. **Legend**: Comparison of provirus genome maps using the clinker comparison tool (see methods). DHIV-1 has been included (second row). Provirus groups A-E, based on whole genome similarity (VIRIDIC), are indicated at the left side. Provirus names are shown at the left, next to the genome map they refer to, and their nucleotide accessions are shown at the right side. Protein-coding genes are represented by colored arrows, with their direction showing the coding strand. Shading between the corresponding protein-coding genes of different genomes indicate protein sequence similarity (see identity key below). Arrow fill colors (except grey) represent protein similarity groups, while grey arrows only represent a coding sequence. In the top three rows, some genes are labeled, and the outward facing arrows above the first row indicate the capsid morphogenesis and genome packaging operons (operons 1 and 2). Scale bar (kb) is shown below.

Between the outwardly facing capsid and packaging operons of all proviruses is a short, AT-rich, non-coding region that is conserved in size (122-131 bp) and sequence. In Figure 3 it appears as a thin, central, unannotated (uncoloured) band that runs vertically through the aligned genome maps. The relatively AT-rich nature of this region is shown in the G+C% plot of Figure S1. In Halfvol2, this sequence is 129 bp, 42.6% G+C (genome average of 62.2%) and shows 89.2% nucleotide identity with the set of most closely related proviruses. It contains multiple promoter-like motifs (TATA boxes) that could drive transcription of the flanking coding sequences. This region must also include repressor binding sites to control the transcription of lytic cycle genes during the provirus state.

The integrase gene (pink) at the right end is also conserved but shows poor vertical alignment because of the high variability of genes found in the region between the end of operon 2 and the terminal integrase (referred to as the right variable region), with many of these genes being unrelated and of unknown function. To a lesser extent, a similar variability in gene composition occurs between the left end conserved genes and the end point of operon 1 (referred to as the left variable region).

A remarkable number of proteins (13 of 29) of the Ethiopian virus DHIV-1 are homologous to proteins of the proviruses, such as Halfvol2 and Saliruv1, as can be seen in the top three rows of Figure 3. Even the gene synteny is strongly conserved between DHIV-1 and Halfvol2-related proviruses. Of particular interest are the similar capsid proteins, packaging ATPase, and transmembrane-domain proteins, which are discussed further in the following sections.

### 3.4 Clustering of provirus and DHIV-1 proteins into similarity groups

To assist comparison, the proteins of the uniformly annotated proviruses were clustered into similarity groups, as described in Suppl. Text S4. If homologs were detected in DHIV-1, these were added to the corresponding similarity groups. Briefly, the proteins were initially grouped using BLASTp (E-value ≤ 10^-4^). In some cases, more sensitive searches (BLASTp with E-value ≤ 0.1) added further proteins to existing groups. A total of 69 similarity groups were defined and labeled S01 to S69 (Suppl. Table S3). Some groups contained proteins from only two proviruses, while the most conserved proteins are encoded by every provirus, and also in DHIV-1. Gene order was found to be conserved among the proviruses, which allowed the protein groups to be numbered consecutively along each provirus genome from the left to right ends, with very few exceptions.

In general, the proteins from each protein group were analyzed as follows: sequences were aligned with MAFFT, protein domains were detected with InterProScan, CxxC motifs were identified, transmembrane domains were predicted with TMHMM, and viral homologs were sought by BLASTp against the PHROG and NCBI RefSeq viral databases (see methods). This information was considered for the annotation of the proteins, with all members of a similarity group being annotated identically.

As stated above, the most conserved proteins occur not only in all proviruses, but also in DHIV-1. Other proteins occur in all proviruses but not in DHIV-1. These highly conserved proteins were examined in more detail (see below), along with the proteins encoded by neighbouring genes. Mutually exclusive protein group pairs were identified, where a highly conserved group lacks only a few (pro)viruses, and just these build the other group. An example is seen with groups S30 and S31, which together cover all proviruses and also DHIV-1. In this case, group S31 has only three proteins, from Saliruv1, Salinsv1 and DHIV-1, while group S30 has proteins from all other proviruses *except* these three (see below). Overall, a total of 13 DHIV-1 proteins (out of 29) were found to occur in protein groups together with provirus proteins, firmly establishing a close connection.

### 3.5 Inferred operons of Halfvol2 and gene transcription based on strand-specific RNA-seq data

The 34 genes of Halfvol2 (see Suppl. Table S2) are organized into five predicted transcription units (section 3.3). In the linear, provirus form depicted in panels B and C of Figure 4, operon 5 is split into two parts: 5a, which begins near the right (3′) end of the genome, and 5b, which lies at the left (5′) end. In the activated (circular) form, these two parts would be continuous. Next from the left (5’) end is operon 1, encoded on the reverse strand, which contains 10 genes (P14 to P05, HVO_0373 to HVO_0363). Six of the encoded proteins have a predicted transmembrane domain. Five of the genes are conserved in (nearly) all of the proviruses described in this study, and two even have a homolog in DHIV-1. One of those is HVO_0372 (P13) which is the major capsid protein according to structural analysis (see below). This operon can be considered a capsid morphogenesis module.

**Figure 4.**
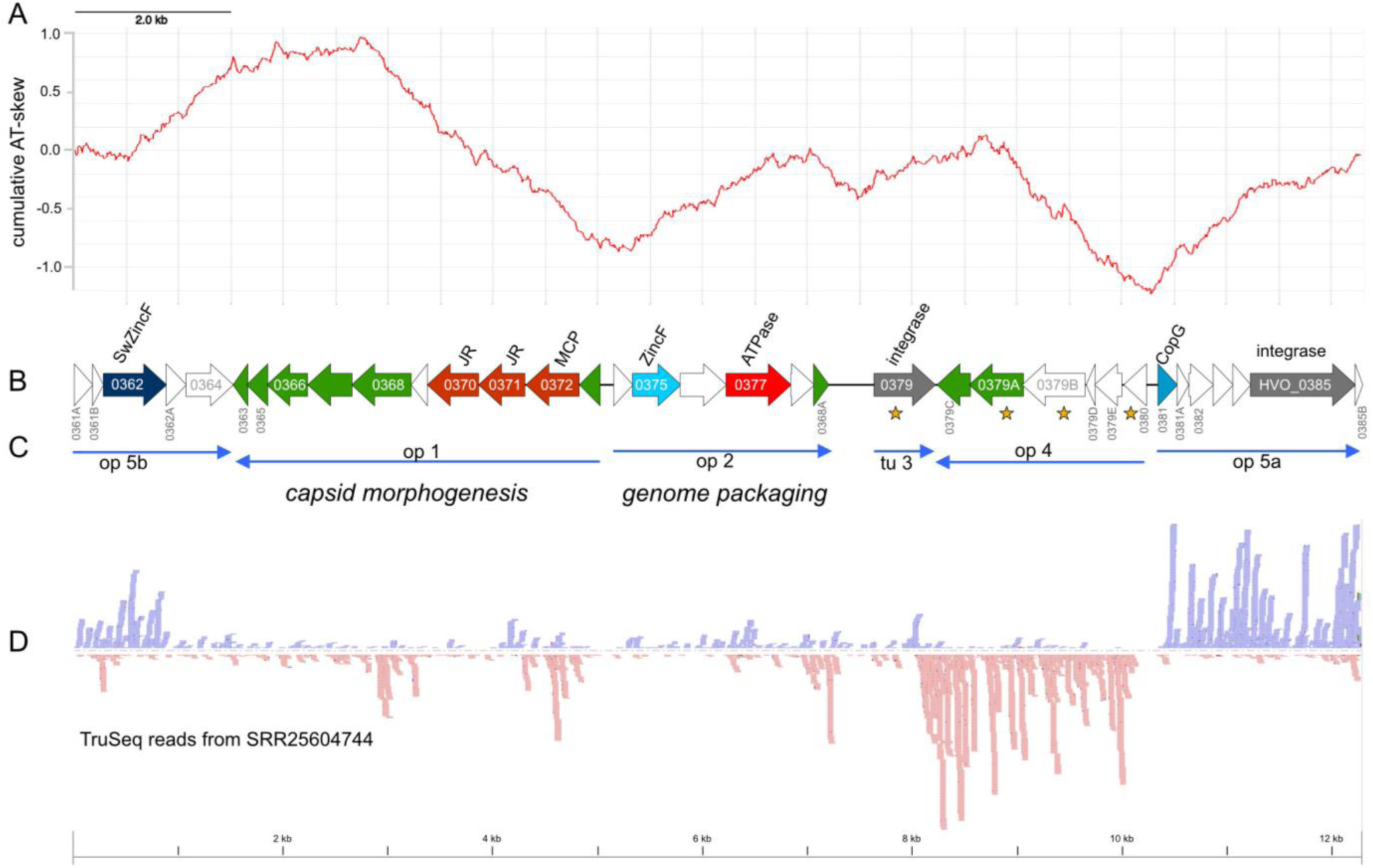
Gene map of Halfvol2 showing cumulative AT-skew, operon structure and transcription. **Legend:** Gene map of Halfvol2 (B) with most protein-coding genes labeled using locus tag numbers (without the HVO_ prefix). Green arrows represent proteins predicted to contain transmembrane domains. Orange stars below genes indicate the encoded protein has been proteomically detected in *Haloferax volcanii* cells (Schulze *et al*., 2020). MCP, major capsid protein; SJP, single jelly-roll protein; ZincF, zinc finger domain protein; SwZincF, swim zinc finger domain protein; CopG; CopG domain protein. (A) cumulative AT-skew plot of Halfvol2 (see methods). (C) The predicted operon structure of Halfvol2, with operons labeled op 1 to op5a/b, and the single gene HVO_0379 labeled transcription unit (tu) 3. (D) TruSeq RNA derived reads from SRR25604744 mapped to Halfvol2. Blue represent forward (top strand) reads, and pink represent reverse (lower strand) reads.

Operon 2 is encoded on the forward strand and contains six genes (P15 to P20, HVO_0374 to HVO_0378A). Four of these are conserved in all of the proviruses described in this study and also have a homolog in DHIV-1. This operon was labeled the genome packaging module, as one of the genes (HVO_0377, P18) codes for a genome packaging ATPase that is structurally similar to the packaging ATPase from Sulfolobus turreted icosahedral virus (STIV) (Dellas *et al*., 2015), and closely similar to DHIV-1 ATPase (Zhou *et al*., 2025) (see below). The region separating these two divergently transcribed operons is ca. 120 nt long, AT-rich, and is highly conserved (see above).

Next is transcription unit (tu) 3, a monocistronic gene that is encoded on the forward strand and encodes one of the two XerC/D-like integrases of Halfvol2 (HVO_0379; P21), the one encoded in the center of the provirus. Nine of the proviruses code for this integrase, and there is a distant homolog in DHIV-1. According to the arcPP project (Schulze *et al*., 2020), the integrase has been identified by proteomic analyses, but sequence coverage is low.

Operon 4 is encoded on the reverse strand and contains 6 genes (P27 to P22, HVO_0380 to HVO_0379C). These genes occur in the right variable region of provirus genomes (see section 3.3) and are not highly conserved. The last three genes occur only in one other provirus (Halfasv4). Of the four Halfvol2 proteins which have been identified by proteomic analyses, three are encoded in operon 4 (HVO_0380, HVO_0379B, HVO_0379A).

Operon 5 is encoded on the forward strand, traverses the *attP* site, and contains 11 genes (P28 via the split gene P34/P00 to P04, HVO_0381 via HVO_0385B/HVO_0361A to HVO_0364). Only two of the genes are conserved in all proviruses. One has a copG domain and may have an important regulatory role. The other is the terminally encoded integrase (P33, HVO_0385). This integrase is absent from DHIV-1. The next ORF is split in the provirus (linearized) form, consisting of the N-terminal part (P34, HVO_0385B) and the C-terminal part (P00, HVO_0361A). All proviruses code for such an *attP*-related protein, but their sequences are diverse (see below). In Halfvol2, the split occurs between codons, and this is also the case for all closely related proteins from similarity group S66. Other proviruses (similarity groups S67-S69, singlets in *Salinigranum* proviruses) have the split within a codon (see Suppl. Text S5 and Suppl. Table S4). In all proviruses, the next gene in the operon codes for a small protein with a CxxC motif (see below).

Strand-specific (TruSeq) cDNA reads derived from *Haloferax volcanii* DS2 by (Martinez Pastor *et al*., 2024) were downloaded from NCBI (SRR25604744) and mapped to Halfvol2 using the Geneious RNA mapper within Geneious Prime (v 2026.1.4), and the results are shown in panel D of Figure 4. A total of 7,456 reads (out of 32,242,814) could be mapped, with blue reads representing forward strand transcripts and pink reads representing reverse strand transcripts. Much of Halfvol2 is transcribed. Operons 4 and 5a display the highest read coverages (87 and 51, respectively), and the majority of their transcripts correspond to the coding strand of each operon. The rather high coverage of operon 4 is consistent with the fact that three of the encoded proteins have been proteomically identified (see above). The capsid morphogenesis and genome packaging operons (1 and 2) show the lowest read coverages (10 and 8.4, respectively), indicating that the likely promoters present in the AT-rich intergenic region between operons 1 and 2 are repressed by one or more virus proteins. It is tempting to speculate that the conspicuously transcribed genes found outside of operons 1 and 2, and that encode DNA-binding proteins (e.g. HVO_0362 and HVO_0381, the fully conserved gene in operon 5), are involved. Operon 5b has a read coverage of 19, with some reads extending from the upstream tRNA-Ala (HVO_3020). The isolated integrase gene HVO_0379 has an average read coverage of 22 but much of that value is from counter-transcripts that extend into the coding sequence from operon 4 and may interfere with the expression of HVO_0379. Another potential region of counter-transcription is seen across the coding sequence of HVO_0378A, the last gene of operon 2. At the termini of Halfvol2, reads were found that extended into the genes flanking the integrated provirus, but no reads were detected that traversed the termini of Halfvol2 (i.e. in its circular state). It is concluded that all reads originate from transcripts of the provirus state, and that transcripts from activated (replicating) virus are negligible. RNA-seq data from the study of (Rados *et al*., 2023) were also examined for termini-spanning reads and none were detected.

Above the map of Halfvol2 is a plot of cumulative A-T skew, with rising slopes generally corresponding to forward oriented operons, and falling slopes generally corresponding to reverse oriented operons. This correspondence is particularly evident in regions where two adjacent operons are outwardly facing (operons 1, 2; operons 4, 5a). Counter transcription and extended transcripts (see panel D) may also have contributed to the AT-skew, disturbing the correspondence to annotated genes and operons. This same general correspondence is seen in other provirus genomes (see Suppl. Figure S2), suggesting an underlying mechanism that streamlines nucleotide composition in relation to transcription. Cumulative GC-skews did not appear informative (e.g. panel B of Figure S2)

### 3.6 Provirus proteins with transmembrane domains

Several icosahedral viruses have a lipid layer between the surface proteins and the packaged DNA, and this was considered likely also for Halfvol2 because several proteins had transmembrane domain predictions (Dyall-Smith *et al*., 2021). For reasons detailed in Suppl. Text S6, we used TMHMM 2.0 for transmembrane domain assignment (Krogh *et al*., 2001), rather than deepTMHMM, and the results are not based on individual proteins but were performed and interpreted simultaneously for all members of a similarity group.

Of the 69 groups (Suppl. Table S3), 13 have proteins with a single predicted transmembrane domain (TM1). The position of the TM varies between groups; in 5, the TM domain is C-terminal (TM1/C), in 3 N-terminal (TM1/N), and in 4 in the middle (central, TM1/M); one group consists of extremely short proteins where the TM domain covers nearly all of the sequence (TM1). Some of the TM1 transmembrane protein groups occur in most of the proviruses. Two further groups of proteins contain multiple transmembrane domains (TM2; TM3), but these proteins occur in only a few of the proviruses. None of these TM proteins have functional assignments. Another two groups have proteins with hydrophobic regions where the majority of the similarity group members fall short of a TM domain assignment. One of them is encoded by the first gene of operon 2, a fully conserved gene occurring in all proviruses and in DHIV-1 (see below).

Notably, of the 10 proteins encoded by the capsid morphogenesis operon of Halfvol2 (operon 1), six have a predicted transmembrane domain. The three single jelly-roll capsid proteins do not have transmembrane domains.

Although not highly conserved, the last gene of operon 2 (genome packaging) and the last two genes of operon 4 have predicted transmembrane domains. Several provirus-specific proteins (singlets) also have transmembrane domain assignments. In this subset, multiple transmembrane domains are more frequent (15 TM2 proteins, one each of TM3, TM4, TM6 and TM8).

Overall, the high proportion of proteins with transmembrane regions, and particularly proteins associated with capsid morphogenesis, is consistent with the prediction of a membrane-containing icosahedral virus.

### 3.7 The major capsid protein (MCP) of DHIV-1 is structurally similar to provirus MCPs

In the study by (Zhou *et al*., 2025), DHIV-1 protein P20 was designated the major capsid protein (MCP), based on a careful structural analysis of its single jelly-roll (SJR) domain. In the current study, all 26 proviruses were found to encode a homolog of the DHIV-1 MCP, not only based on sequence similarity (Figure 3; protein group S29) but also by structural similarity (Figure 5). For example, the Halfvol2 and DHIV-1 MCPs share 31.4% aa identity, and their predicted structures could be closely aligned (RMSD=1.53 Å over 160 residues) (panel B of Figure 5). Both have single jelly-roll domains (CATH ID 2.60.120; see https://ted.cathdb.info/uniprot/D4GZZ8) that closely match. More generally, panel A of Figure 5 represents structural comparison of all MCPs using the DALI pipeline (http://ekhidna2.biocenter.helsinki.fi/dali/), and the resulting heatmap indicates most provirus MCPs are strongly similar in structure (DALI scores ≥28) and fall into four similarity groups. The least similar provirus protein was Saliruv1 MCP (P13) (DALI scores of 25.2-27.8). Despite being only distantly related, it still closely matches Halfvol2 HVO_0372 (RMSD=1.49 Å over 160 res) (panel C of Figure 5). The most obvious structural variation among MCPs is their flexible N-terminal regions. N-terminal flexibility was identified as being important for the assembly of the icosahedral bacteriophage PRD1 (Abrescia *et al*., 2004).

**Figure 5.**
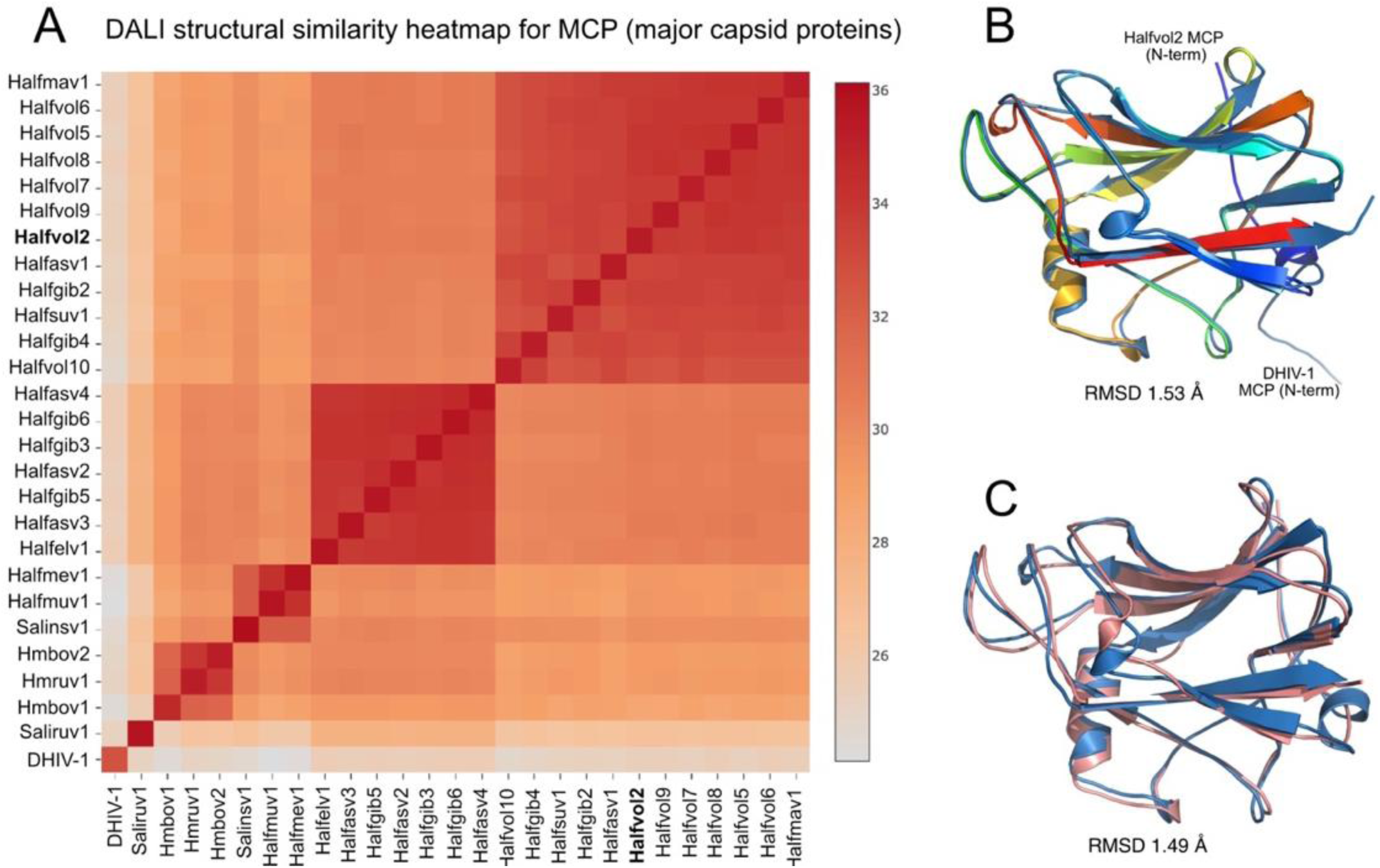
Structural similarity of major capsid proteins (MCP) **Legend**: A, structural similarity of major capsid proteins using the DALI pipeline (Holm *et al*., 2023), summarized as a heatmap. Similarity color scale shown at right. Proviruses are indicated at left edge and at the base of the heatmap. Halfvol2 is bolded, and DHIV-1 MCP has been included (lower left). B, structural similarity of DHIV-1 MCP (P20) and Halfvol2 MCP (HVO_0372). Structures were imported into PYMOL and aligned with the cealign function (RMSD=1.53 Å over 160 residues). The N-termini are labeled. C, structural alignment of Halfvol2 MCP (HVO_0372, blue) and Saliruv1 (P13, salmon). Protein structures were imported into PyMOL and aligned using the cealign function (RMSD=1.49 Å over 160 res).

The MCPs were used to infer a phylogenetic tree (Figure 6), which shows a number of clades with high bootstrap confidence that generally mirror the clusters (A to E) seen in whole genome/proteome analyses (Figures 1 and 2). A notable difference is that Saliruv1 MCP (virus group E) branches with the DHIV-1 protein, at high bootstrap confidence. This is consistent with the similar penton protein candidates that these viruses share (see below). The other difference is that two MCPs (Halfmuv1 P13 and Halfmev1 P15) no longer cluster with group A viruses but instead branch with Salinsv1 P14 (virus group B), hinting at the mobility of capsid morphogenesis genes.

**Figure 6.**
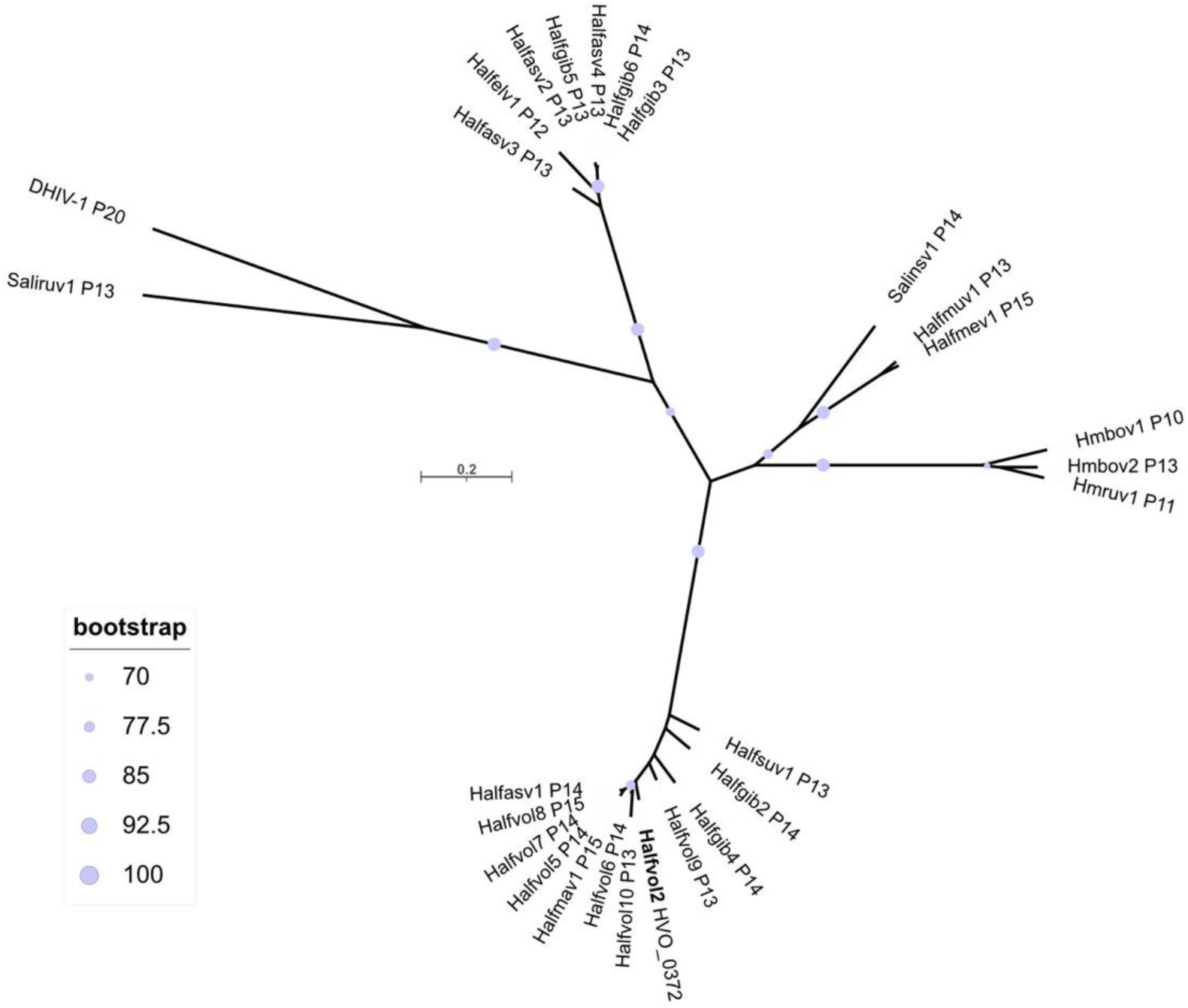
Unrooted phylogenetic tree inferred from major capsid protein (MCP) sequences. **Legend.** Unrooted phylogenetic tree reconstruction based on major capsid proteins (similarity group S29), including DHIV-1 P20 MCP. Proteins were aligned using MAFFT and the tree calculated using PhyML (maximum likelihood) within Geneious Prime. Halfvol2 MCP is in bold font. Bootstrap confidence values (100 repetitions) are indicated by light blue circles at branch points (see key at the lower left). Scale bar represents 0.2 inferred substitutions per site.

### 3.8 Potential for hexamer or pentamer formation by provirus jelly-roll proteins

Reasoning that the provirus capsids will be icosahedral, as proposed for DHIV-1, then the three SJR proteins of Halfvol2 (HVO_0372, HVO_0371 and HVO_0370) are likely to form hexamers and pentamers, either as homo- or hetero-multimers. The three proteins are encoded by consecutive genes in operon 1. First, the ability to form homomultimers was examined with AlphaFold 3 (https://alphafoldserver.com) (Abramson *et al*., 2024). Increasing copies of each protein (2-6) were submitted for structure prediction, and the results summarized in Table 3. For the MCP (HVO_0372), there was poor support for multimer formation as their ipTM scores were all less than 0.4, far below the generally accepted threshold of 0.8 (Genz *et al*., 2025; AlphaFold_Server_Team, 2026). In addition, none of the predicted complexes were circular multimers. The pentameric model was an incomplete circle, and hexamers were predicted to behave like a pentamer with an additional laterally attached subunit. The MCPs of the other proviruses, and DHIV1, were also examined in the same way, and although all had ipTM values < 0.8, eleven of the predicted complexes were flat, circular, symmetrical hexamers of which two, Saliruv1_P13 and DHIV1_P20, had scores of 0.70 and 0.72, respectively. All other MCPs had much lower ipTM scores < 0.5. This could be interpreted as the MCP requiring other interacting partners to form capsomeric units, as exemplified by the VP7-VP4 heterodimers found in capsids of SH1 and HHIV-2, and the involvement of membrane proteins and pentons (Jaalinoja *et al*., 2008; Jaakkola *et al*., 2012). The possibility of heteromultimers of SJR domain proteins was also assessed, however heterodimer (HVO_0371 and HVO_0370) and heterotrimer (HVO_0372, HVO_0371 and HVO_0370) submissions both returned complexes with very low ipTM scores (0.08, 0.12, respectively).

**Table 3.** Confidence scores for homomultimer predictions of provirus jelly-roll domain proteins^a^.

| **Protein** | **# copies** | **ipTM** | **pTM** | **ring forming** |
|---|---|---|---|---|
| HVO_0372 (MCP) | 3 | 0.25 | 0.47 | - |
| HVO_0372 (MCP) | 4 | 0.25 | 0.42 | - |
| HVO_0372 (MCP) | 5 | 0.25 | 0.39 | - |
| HVO_0372 (MCP) | 6 | 0.37 | 0.46 | - |
| HVO_0371 | 3 | 0.54 | 0.64 | - |
| HVO_0371 | 4 | 0.62 | 0.68 | partial |
| HVO_0371 | 5 | 0.82 | 0.83 | + |
| HVO_0371 | 6 | 0.86 | 0.86 | + |
| HVO_0370 | 3 | 0.65 | 0.71 | - |
| HVO_0370 | 4 | 0.57 | 0.64 | partial |
| HVO_0370 | 5 | 0.90 | 0.90 | + |
| HVO_0370 | 6 | 0.86 | 0.87 | + |
| Saliruv_P12 | 3 | 0.42 | 0.47 | - |
| Saliruv_P12 | 4 | 0.30 | 0.36 | partial |
| Saliruv_P12 | 5 | 0.88 | 0.88 | + |
| Saliruv_P12 | 6 | 0.85 | 0.86 | + |
| Halfgib5_P11 | 3 | 0.51 | 0.64 | - |
| Halfgib5_P11 | 4 | 0.44 | 0.54 | partial |
| Halfgib5_P11 | 5 | 0.89 | 0.90 | + |
| Halfgib5_P11 | 6 | 0.84 | 0.86 | + |
| Salinsv1_P12 | 3 | 0.20 | 0.39 | + |
| Salinsv1_P12 | 4 | 0.61 | 0.66 | + |
| Salinsv1_P12 | 5 | 0.63 | 0.68 | + |
| Salinsv1_P12 | 6 | 0.31 | 0.39 | + |

<sup>a</sup> #copies, number of copies of protein sequence submitted to AlphaFold 3. ipTM, interface predicted template-modelling score. pTM, predicted template-modelling score.

Confidence scores for homomultimer predictions for HVO_0371 and HVO_0370 are given in Table 3. Only the pentamer and hexamer models had high confidence scores (ipTM > 0.8), and complexes were seen to be circular, flat and symmetrical (Figure S3, panels A and B). Their subunits were all positioned with their beta-barrels aligned roughly perpendicular to the plane of the ring, with the N- and C-termini projecting from the same face of the ring, forming short unstructured extensions. The similar confidence scores of pentamer and hexamer forms do not indicate which is the natural oligomer.

The jelly-roll protein P12 of provirus Saliruv1 is unusual as it is much longer (187 aa) than other provirus proteins of similarity group S25, which average 114 aa (Figure 3 and Suppl. Text S4). It is also the only provirus protein predicted to have two (instead of one) jelly-roll domains; one at the N- and the other at the C-terminus, and these are connected by a 24 aa long flexible linker. The protein is similar in length, sequence and predicted structure to DHIV-1_P21. Homomultimer prediction results for Saliruv1_P12 are summarized in Table 3. Only the pentamer and hexamer models have confident ipTM support, and the predicted complexes consist of two, flat, symmetrical rings, one on top of the other, connected by a short, slim, helical bundle, giving it a dumbbell-like shape. The jelly-roll domains are aligned normal to the plane of each ring but, due to the helical connector, the two domains of each protein are not directly underneath each other. Examples of pentamers and hexamers are given in Figure S3. The confidence scores were similar for pentamer and hexamer forms, and do not allow to pinpoint the natural oligomer.

The C-terminal jelly-roll domain of Saliruv1_P12 aligns closely with the predicted structures of the other provirus members of group S25, and an example with Halfgib5_P11 (RMSD =1.86 Å over 80 aa) is provided in Figure S4. Saliruv1_P12 and DHIV-1_P21 appear to be a fusion of two JR domains.

Next, the shorter members of the S25 group of jelly-roll proteins (a group without a Halfvol2 protein), were tested for their ability to form homomultimers, and a representative example (Halfgib5_P11) is given in Table 3. Only the pentamer and hexamer complexes have good ipTM scores, and the predicted structures are flat, symmetrical and circular (panel E of Figure S3). Again, the ipTM scores are similar for pentamer and hexamer complexes.

Finally, Salinsv1 is remarkable because it is the only provirus that is represented in the S28 group of jelly-roll proteins, but in neither group S27 nor group S25 (Suppl. table S5). Besides the SJR protein Salinsv1_P13 from group S28, it encodes the singlet protein Salinsv1_P12, the encoding genes being immediately adjacent. AlphaFold 3 prediction shows that Salinsv1_P12 also contains a jelly-roll domain. Homomultimer modeling returned complexes with ipTM scores below 0.8 (Table 3). All were flat, ring-forming, and symmetrical, with the pentamer having the highest confidence score (0.63).

The complement of non-MCP SJR proteins differs between the proviruses when viewed at the protein level, but are identical when viewed at the domain level, and this also holds true for DHIV-1. Besides its MCP, DHIV-1 has one SJR protein, and this is also the case for Saliruv1, while all other proviruses have two additional SJR proteins. However, DHIV-1 and Saliruv1 have a protein with two JR domains that are separated by a flexible linker. Thus, at the domain level, all genomes code for two SJR domains in addition to that of the MCP. For an overview of the non-MCP SJR proteins and their assignment to similarity groups see Suppl. Table S5.

Icosahedral viruses have a five-fold symmetry at their vertices, and these positions are usually occupied by penton proteins. A relevant example is the icosahedral, membrane-containing halovirus SH1 (Jaalinoja *et al*., 2008). It is likely that the non-MCP SJR provirus proteins are penton proteins but their similar ipTM confidence scores for pentamers and hexamers means a structure-based function assignment is not possible. They remain candidates to be penton proteins. Alternatively, the virus geometry may deviate from being perfectly icosahedral.

### 3.9 Further highly conserved proteins encoded in operon 1

Curiously, the proteins encoded by the first gene of operon 1 represent a mutually exclusive pair of protein groups (groups S30 and S31). The proteins from Saliruv1, Salinsv1 and DHIV-1 form group S31, and these (pro)viruses are the only ones not represented in group S30. We hypothesize that these proteins are isofunctional because they all are similarly short (S30: 65-66 residues; S31: 76-93 residues) and have a single central (middle) transmembrane domain assigned (TM1/M). Being encoded in all proviruses and in DHIV-1, and being the first gene of operon 1, encoded directly adjacent to the gene of the MCP, the proteins can be assumed to have an important function in capsid assembly.

Group S20 has members from all proviruses and also from DHIV-1, indicating these proteins provide an important function, probably in capsid assembly. However, the sequences are highly diverse and are affected by domain fission. We define 8 variants, each with a lead protein (V1 Halfgib2_P10; V2 Halfgib5_P08; V3 Hmbov1_P07; V4+V5 (domain fission proteins) Halfvol6_P10 (C-terminal part, long) and Halfvol6_P09 (N-terminal part, short); V6 Saliruv1_P08; V7 Salinsv1_P10; V8 DHIV1-P22). All versions, except V5, have one assigned transmembrane domain which is C-terminal. V5, resulting from domain fission, corresponds to the N-terminal part of domain-fused proteins (e.g. from V1) and thus is not expected to have a TM domain. HVO_0368 belongs to V4, but Halfvol2 lacks a gene coding for the N-terminal domain represented by V5.

A member of group S16 is also encoded in every provirus and in DHIV-1. They have a predicted C-terminal transmembrane domain. AlphaFold 3 prediction of homomultimers have low ipTM scores and thus do not support any speculation on the function of this protein.

### 3.10 The genome packaging ATPase

In all proviruses, the virus genome packaging ATPase is encoded by the fourth gene in operon 2 (Figures 3 and 4), and their protein sequences and predicted structures are highly conserved, as is also the case for the first three genes of operon 2. An inferred phylogenetic tree based on ATPase sequences is given in Figure 7 (panel C), and a DALI heatmap of pairwise structural similarity is presented in Figure 8. In the tree, the major clades are seen to correspond closely to the groups obtained from whole genome methods (ViPTree and VIRIDIC, see section 3.2). For example, the Halfvol2 ATPase branches within a group of fourteen proteins that exactly match the proviruses of group A in Figures 1 and 2. Although the DHIV1 ATPase (P14) is the most distant branch in the tree and shows the lowest structural similarity values in the DALI heatmap (23.6-25.1; Figure 8), its structure is very similar to those of the proviruses, as demonstrated in panel A of Figure 7. Here, the predicted structures of Halfvol2 (HVO_0377) and DHIV1 (P14) align well (RMSD 2.34 Å over 200 aa). Panel B shows the alignment between members of different provirus clades (Halfvol2 HVO_0377, and Saliruv1 P18; see panel C). They align even more closely (RMSD 1.71 Å over 200 aa).

**Figure 7.**
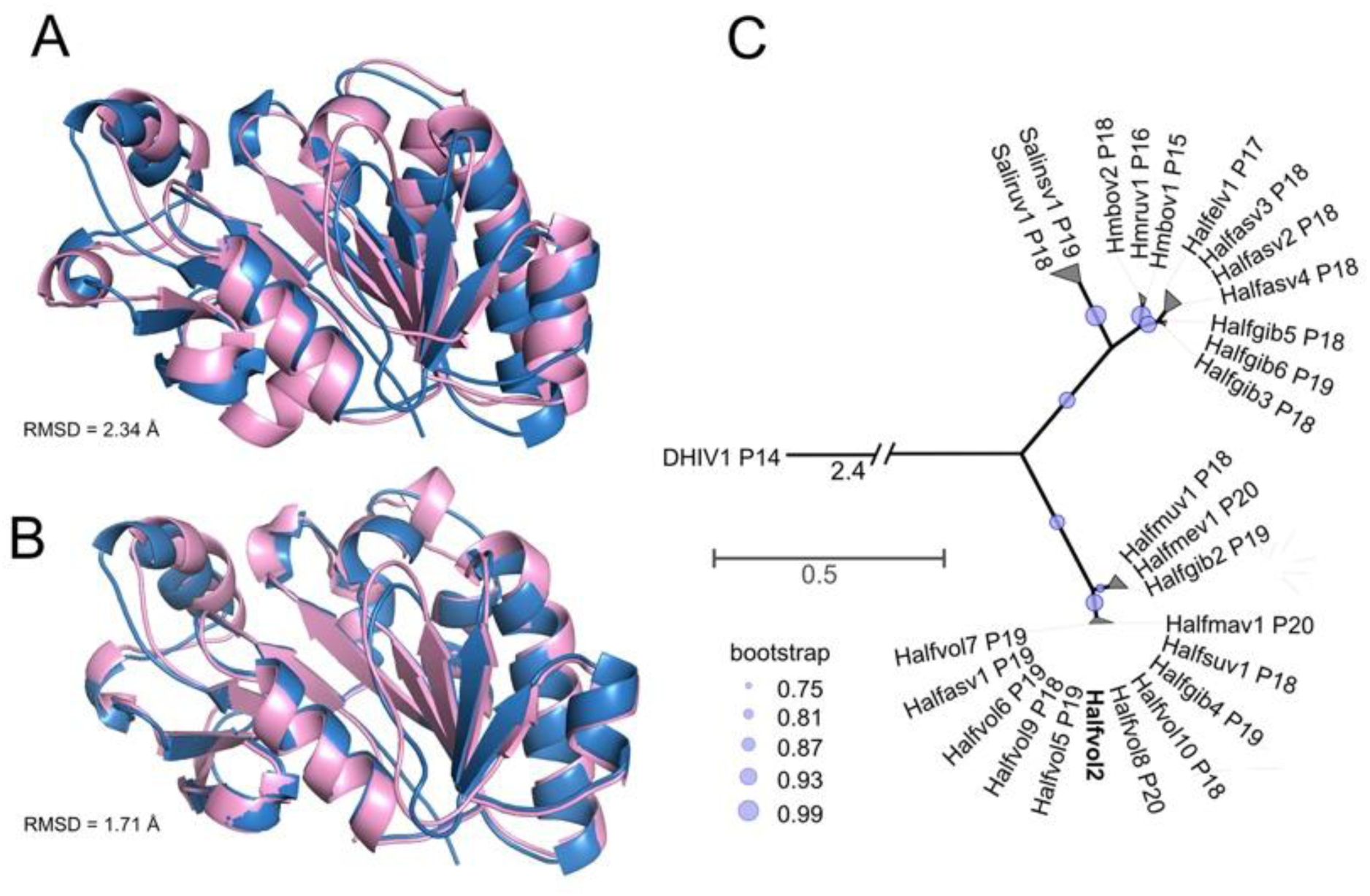
Comparison of predicted structures of packaging ATPases and their inferred phylogeny. **Legend.** A, aligned structures of Halfvol2 ATPase (HVO_0377, blue) and DHIV-1 ATPase (P14, pink). Structures were imported into PyMOL and aligned with the cealign function (RMSD 2.34 Å over 200 residues). B, aligned structures of Halfvol2 ATPase (HVO_0377, blue) and Saliruv1 ATPase (P18, pink). Structures were imported into PyMOL and aligned with the cealign function (RMSD 1.71 Å over 200 residues). C, phylogenetic tree reconstruction using protein sequences of provirus packaging ATPases (including the DHIV-1 homolog). Bootstrap values are indicated by the light blue circles (see color key), and the scale bar (0.5) represents expected amino-acid substitutions per site. The branch for DHIV-1 ATPase has been truncated (double line) and the branch length value given underneath (2.4).

**Figure 8.**
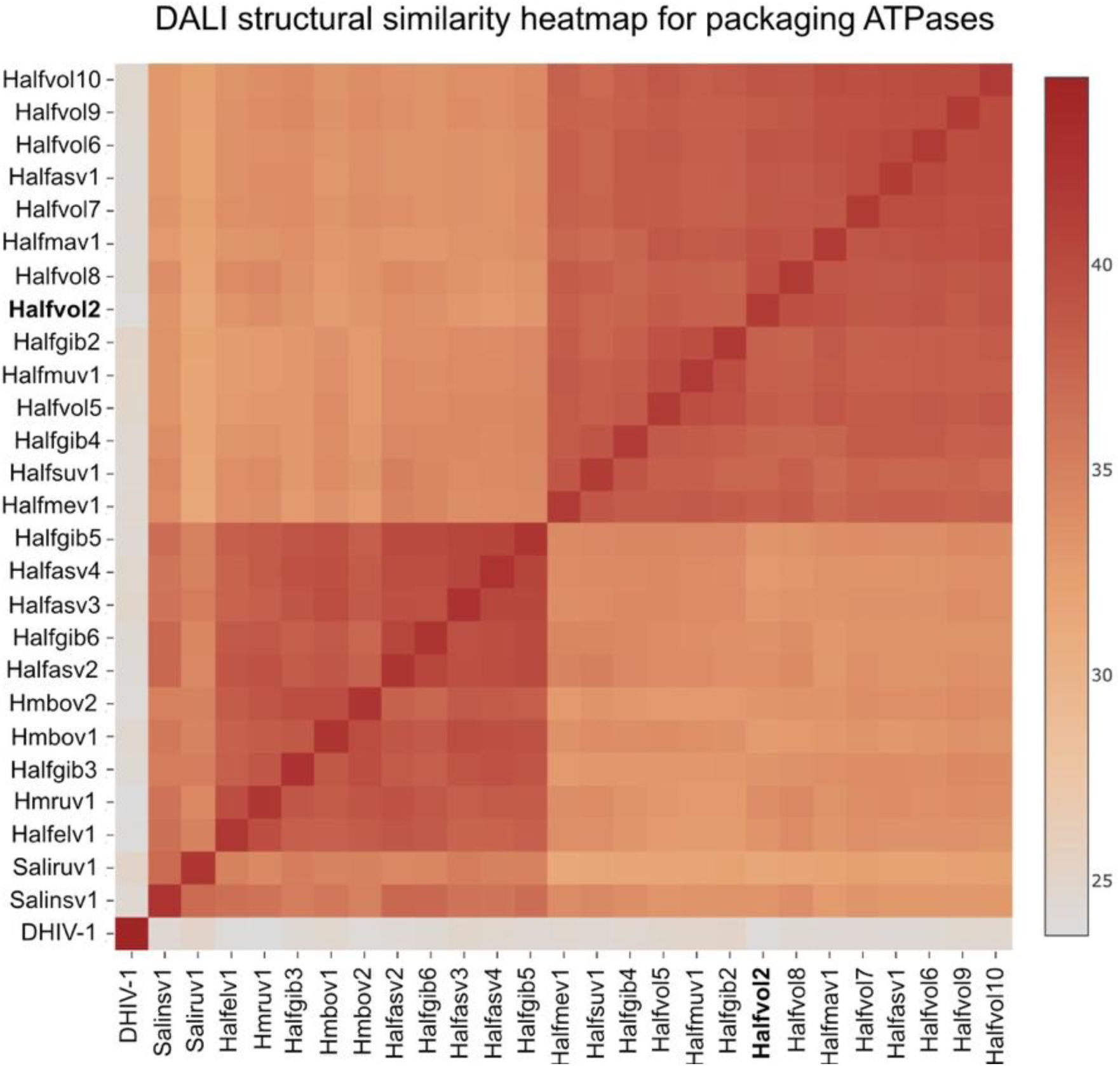
Structural similarity heatmap of provirus packaging ATPases. **Legend**. Structural similarity of provirus packaging ATPases using the DALI pipeline (Holm *et al*., 2023), summarized as a heatmap. Similarity color scale shown at right. Proviruses indicated at left edge and at the base of the heatmap. The Halfvol2 ATPase is bolded.

The DHIV-1 P14 protein has previously been classified within the FtsK-HerA superfamily of ATPases (Iyer et al., 2004, Thomsen & Berger, 2008, Zhou et al., 2025), as is the packaging ATPase from Sulfolobus turreted icosahedral virus (STIV) (Dellas et al., 2015). The results of the current study confirm that the provirus ATPases also belong to this superfamily. Packaging ATPases are often strongly conserved in structure among related viruses, and along with capsid proteins are increasingly used for identifying broad evolutionary relationships (Koonin *et al*., 2024).

The packaging ATPase complex of phage PRD1 has been elucidated by cryo-electron microscopy (Hong *et al*., 2014), and functions in both DNA packaging and DNA delivery. On the virus, it replaces one of the penton positions and forms a complex with additional proteins. We subjected the Halfvol2 packaging ATPase to AlphaFold 3 structure prediction. Homopentamers and homohexamers are returned as planar rings, but with low ipTM scores. Various combinations of the ATPase with one or several of the earlier genes in operon 2 were tested in a 1:1 ratio at various multiplicities using AlphaFold 3 structure prediction. However, all returned structures had low ipTM scores.

### 3.11 A conserved module of an integrase, a protein encoded on an attP-traversing gene, and a small protein with a CxxC motif

A short *attP*-traversing protein-coding gene was present in all proviruses. In the circularized form of the viral genome this was always found directly upstream of a CxxC motif protein and immediately downstream of a XerC/D integrase gene, forming a conserved gene module within a larger operon (section 3.5). The same conserved module is also present in pleolipoviruses such as Halfvol1 and SNJ2 (Dyall-Smith et al., 2021), and recent work with SNJ2 (Wang et al., 2026) has confirmed that the gene for its *attP*-related protein (ORF26) is expressed in vivo (see Discussion). The integrase is highly conserved in Halfvol2-related proviruses, with all belonging to the same similarity group (S65). The *attP*-related proteins are more diverse in sequence, have no conserved protein domains, and are spread across four similarity groups (S66 to S69, thus belonging a mutually exclusive protein group set) and two singlets that generally follow the inferred phylogeny based on whole genome/proteome trees (Figs 1 and 2). For example, the Halfvol2 protein (HVO_0385B and HVO_0361A, con**c**atenated) is in the largest group (S66) with 12 members, and all are from proviruses belonging to group A. Most of the CxxC motif proteins belong to similarity groups S01 (16/26) or S02 (7/26). Proviruses encoding an S01 protein (which carries two CxxC motifs) have a following gene coding for a much longer, SWIM zinc finger domain protein (group S07), while most proviruses encoding an S02 protein (which only has one CxxC motif) have a following gene encoding another small protein with a single CxxC motif. Exceptions are Hmbov1 and Hmruv1, which code for only one CxxC domain protein and Hmbov2 which encodes a provirus-specific singlet with two CxxC motifs upstream of the group S02 member. The functions of *attP*-related and CxxC motif proteins remain unknown, and structure predictions were not informative.

### 3.12 Defensive strategies

The avoidance of CTAG and GATC sites in halovirus genomes has been well documented (Tang *et al*., 2002; Tang *et al*., 2004; Dyall-Smith *et al*., 2020), and reflects the widespread occurrence of restriction systems targeting those motifs (Allers *et al*., 2010; Fullmer *et al*., 2019). In the current study, most of the provirus genomes also avoid CTAG and GATC motifs (Supp Table S6), and the distribution of sites within genomes shows they are often clustered within the two variable gene regions either side of the core operons involved in capsid morphogenesis and DNA packaging. Two such examples are shown in Figure S1. The variable regions likely carry accessory genes and represent foreign DNA, as evidenced by many having a significantly lower G+C% than the genome average.

Group S37 provirus proteins returned strong matches (expect values of < 10^-12^) when submitted to two anti-prokaryotic immune system databases; dbAPIS (pro.unl.edu/dbAPIS) and Anti-CRISPRdb 3.0 (www.anti-crisprdb-v3.site). The S37 proteins are closely related, relatively short (78-79 aa), and carry a PGDYG domain (PFAM PF14083), with unknown function.

The top match in the anti-crisprdb database was to AcrIIA7 of *Megasphaera elsdenii* (WP_081009421.1), a protein that has a defense-related domain (Tad2, PFAM PF11195) fused to an N-terminal PGDYG domain (PF14083). For further details on AcrIIA7 (Sahakyan *et al*., 2023; Li *et al*., 2024; Lee and Park, 2026) see Suppl.Text S7. In the dbAPIS database, matches were to protein families APIS331 (CLAN001) and APIS303 (CLAN003), both of which are uncharacterized. Other members of clans CLAN001 and CLAN003 are stated to interfere with the host defense system Thoeris (Khan *et al*., 2026). APIS331 has a sequestin domain (IPR054052, PFAM PF21825) in its C-terminal region. APIS303 has a lockin domain (IPR059796, PFAM PF26760) in its C-terminal region. However, the match of S37 protein members to APIS331 and APIS303 is to the PGDYG domains present in the N-terminal regions of those proteins.

Sequestin and lockin are “sponge proteins” which bind signaling nucleotides in cavities of homomultimers. These cavities are covered by positive surface charges to allow for binding of signaling nucleotides. They were identified by structural modeling (Tal *et al*., 2026). The approach was based on the observation that domains of sponge proteins are quite frequently involved in domain fusions. Thus, it is well possible that the PGDYG domain (PF14083) might also have the capability to form a sponge protein. To analyze for this, homomultimers were subjected to AlphaFold 3 analysis. A 6-mer of Halfvol8_P21 forms an outer shell enclosing an empty interior (dimer of trimers) (the ipTM value of 0.78 is close to the 0.8 threshold). Such a structure would be consistent with group S37 members also being sponge proteins which bind virus defense signaling molecules.

As revealed by comparison to the NCBI refseq viruses (see Suppl.Text S8), the genome of Haloterrigena jeotgali icosahedral virus 1 (HJIV-1) encodes a PGDYG domain protein (HJIV1gp15) of similar length (72 aa) and predicted structure to the provirus S37 group. A comparison of the Halfvol8 (FQA18_18575; Halfvol8_P21) and HJIV-1 (HJIV1gp15) proteins showed close similarity of their predicted structures (RMSD=1.27 over 64 aa) (Suppl. Figure **S5**). For further details on HJIV1gp15 and its taxonomic status (Roh *et al*., 2009) (Cha *et al*., 2015; Xiong *et al*., 2019; de la Haba *et al*., 2021) see Suppl.Text S7.

## 4. Discussion

More than 20 additional examples of Halfvol2-like proviruses were identified in this study, extending the diversity of this group to 21 viral genera and at least four families. They were found in the genomes of at least ten species which belong to three genera of halobacteria and were integrated at three different tRNA genes. Prior to 2021, Halfvol2-like proviruses were unknown, and even with more examples they share so little sequence similarity to other known viruses that they continue to evade detection in standard bioinformatic searches, such as that by (Zhao *et al*., 2026). Many of the genes annotated for these proviruses do not have a known function. However, a surprising connection to the recently described icosahedral virus DHIV-1 (Zhou *et al*., 2025) was revealed by structural comparison of their capsid proteins, in particular the MCP, which is a jelly-roll domain protein. The use of protein structure, particularly of capsid proteins, has become increasingly important in virus classification and for detecting distant relationships among otherwise disparate viruses (Zhou *et al*., 2024). Recent genomic and metagenomic surveys have shown there is a much greater diversity of haloviruses than previously thought (Zhou *et al*., 2025; Aldeguer-Riquelme *et al*., 2026), and given the example of the Halfvol2-like viruses, it is likely that novel viruses remain to be discovered, even in existing data. Better tools need to be developed to search for them and predict their properties and likely morphology.

All the provirus genomes share a set of core genes and synteny, in particular the two outwardly facing operons involved in capsid morphogenesis (Halfvol2 operon 1) and genome packaging (Halfvol2 operon 2). The AT-rich region between these operons must include important signals for maintaining the provirus (temperate) state and are an attractive target for future research to understand the delicate genetic controls involved and their functions. Fortuitously, the first such provirus was found in *Hfx. volcanii*, a model species with many genetic tools available (Pohlschroder *et al*., 2025), including provirus-free strain (Di Cianni *et al*., 2025). This could provide the basis for virus production and subsequent analysis of virions by cryoEM, a technique successfully used on other haloviruses such as the membrane-containing icosahedral virus SH1 (Jaalinoja *et al*., 2008) and tailed virus HFTV1 (Zhang *et al*., 2025).

This study confirmed the widespread nature of *attP*-related proteins in Halfvol2-related proviruses (Dyall-Smith *et al*., 2021), as they were not only present in the genomes of all newly described proviruses but also positioned immediately upstream of a gene encoding a small CxxC motif protein. The function of *attP*-related proteins in these proviruses (or in pleolipoviruses) is currently unknown, but recent work with the pleomorphic haloarchaeal virus SNJ2 (Wang *et al*., 2026), has made significant progress. The *attP*-related protein of SNJ2, ORF26, (a) was expressed in vivo as a stable protein, (b) its gene (*orf26*) is transcribed as part of a long (11 gene) operon, and (c) mutational analysis, resulting in protein truncation, showed that the proteins expressed from each of the 11 genes (including *orf26*) were required for SNJ2 genome replication. It is likely that the provirus *attP*-related proteins have an equivalent function to ORF26 of SNJ2, given their context and conserved gene synteny (encoding: integrase » *attP*-related CDS » CxxC protein).

The intricate nature of icosahedral capsids and their complex protein interactions places strong constraints on mutations that alter protein structure or interface bonding, which is why capsid proteins, including JR proteins, are often highly conserved in structure even when amino acid similarity is low (Ravantti *et al*., 2020; Koonin *et al*., 2024). This is why they are increasingly used in discerning deep evolutionary relationships (Baquero *et al*., 2020; Simmonds *et al*., 2025). The SJR MCP of all the proviruses was strongly conserved in structure, and also closely similar to the MCP of DHIV1, indicating a shared ancestry. Differences in the other (non-MCP) JR proteins delineate major evolutionary shifts, such as the singleton JR capsid protein present in Salinsv1; the mutually exclusive JR protein groups S27 and S25 (short form) in most proviruses; and the exceptional example of Saliruv1, with a dual JR protein like that of DHIV1. In summary, all proviruses carry capsid proteins with a total of three JR domains, either in two proteins, or in three. This likely reflects an underlying similarity of capsid structure. The morphology of these viruses, when they are eventually imaged, will no doubt be as novel as their sequences.

## Supplementary Materials

Figures S1 to S5

Tables S1 to S6

Texts S1 to S8

## Data Availability Statement

The accessions for the sequences analyzed in this study are provided in Table 1. Project data (DNA sequences, protein sequences, annotations in GenBank format) have been deposited at zenodo under DOI:10.5281/zenodo.24677134.

## Acknowledgments

We thank Anita Marchfelder for insightful discussions and continued support.

