## Supplementary Figures, Tables and Texts for "Virus DHIV-1 and *Haloferax* provirus Halfvol2 are re-lated and define a (pro)virus group with at least 26 members"

### Supplementary Figures, Tables and Text.

**Figure S1**. Distribution of GATC and CTAG sites in Halfelv1 and Hmruv1 genomes

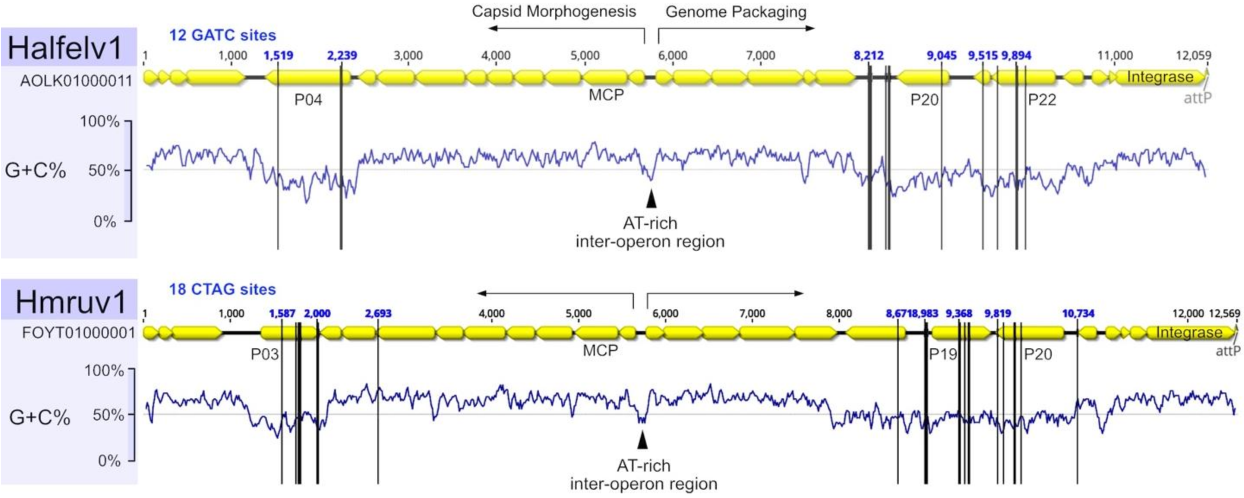


**Legend.** <u>Upper panel</u>: Halfelv1. Positions of the 12 GATC motifs present in the Halfelv1 (AOLK01000011) provirus genome are indicated by vertical black lines. These sites are concentrated in the left and right variable gene regions. Annotated coding sequences (CDS) are indicated by yellow arrows, and those CDS with GATC sites have been labelled (P04, P20-P22). The G+C% is plotted below the genome map. The two central core operons are indicated by outwardly facing arrows; Capsid Morphogenesis operon, and Genome Packaging operon). MCP, gene encoding the major capsid protein. The central AT-rich inter-operon region is labelled. Scale above the gene map represent the number of base pairs, counting from the left end. <u>Lower panel:</u> Hmruv1. Positions of the 18 CTAG motifs present in the Hmruv1 (FOYT01000001) provirus genome. The other labelling is the same as in the top panel.

**Figure S2.** Cumulative AT-skew and GC-skew plots of proviruses and DHIV-1.

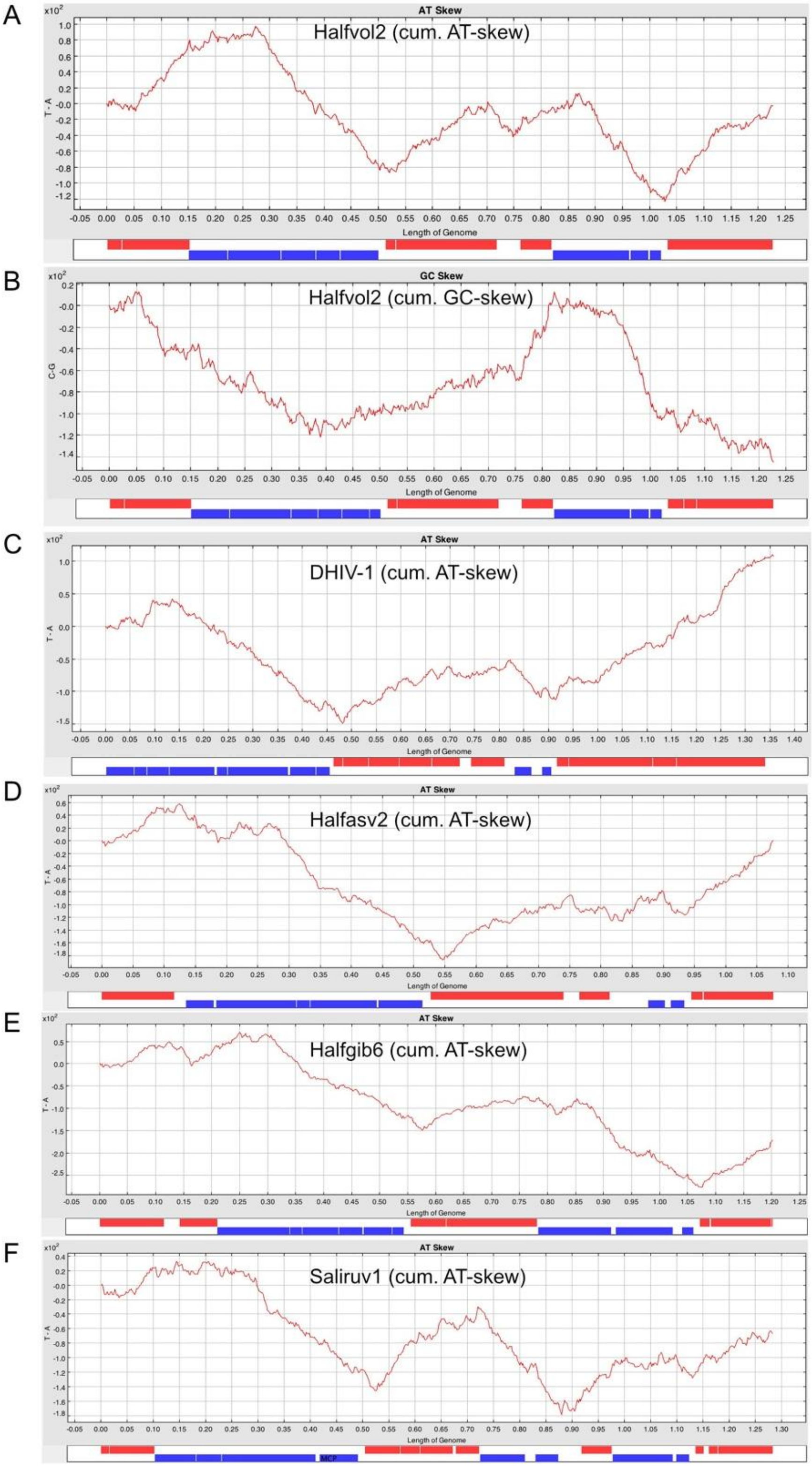


**Legend.** Panels A-F, cumulative AT and GC skew plots of proviruses and DHIV-1 generated using GraphDNA (Thomas *et al.*, 2007) with a 20 nt window setting. Provirus names and type of skew are stated at the top of each panel. Annotated genes are indicated below each plot (red, top strand; blue, lower strand). The x-axis shows the position in each genome (in kb), and the y-axis shows the cumulative difference between C and G bases (C - G) or T and A bases (T − A) from the left (5′) end of each sequence to each position in the virus genome (scale $×10^2$).

**Figure S3.** AlphaFold 3 structure predictions of pentameric and hexameric complexes of jelly-roll capsid proteins

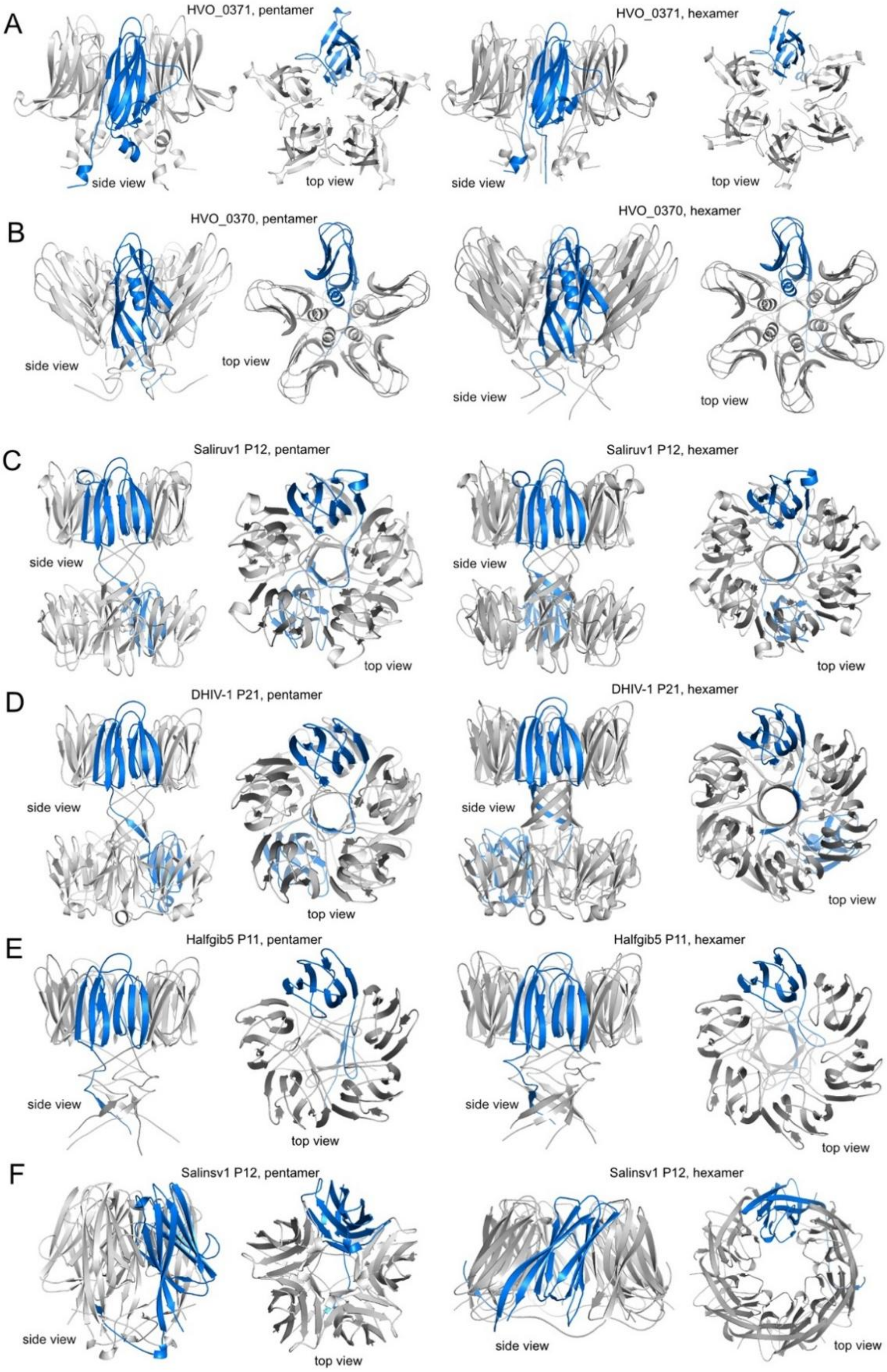


**x**

**Legend.** AlphaFold 3 structure predictions of pentameric and hexameric complexes of jelly-roll capsid proteins, each shown in both side and top view. In each complex, one subunit is coloured blue to highlight the jelly-roll domain while the other subunits are grey. A, Halfvol2 protein HVO_0371. B, Halfvol2 protein HVO_0370. C, Saliruv1 protein P12 (similarity group P25). Each protein has two JR domains, one in each of the two rings, but they are not directly under one another due to the helical connecting bundle. D, DHIV-1 protein P21 (similarity group P25), which has a similar dumbbell-like shape and arrangement of subunits as the predicted Saliruv1_P12 pentamer. E, Halfgib5 protein P11 (similarity group S25). F, Salinsv1 protein P12, with a predicted jelly-roll domain. All homomultimers have ipTM scores above 0.8 except the pentamers D (0.75) and F (0.63) and the hexamers D (0.60) and F (0.31).

**Figure S4**. Structural alignment of jelly-roll domains from domain fusion and domain fission proteins

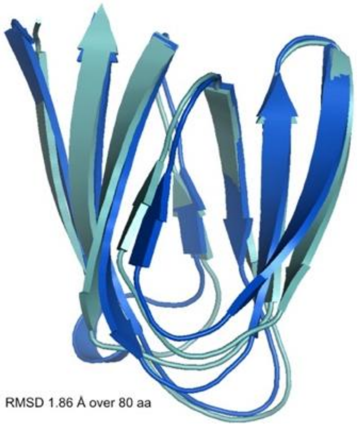


**Legend.** Structural alignment of jelly-roll domains of Halfgib5_P11 (light blue) and the C-terminal JR domain of Saliruv1_P12 (dark blue). Both belong to similarity group S25. Alignment performed within PyMOL using the cealign command. RMSD=1.86 Å over 80aa). The N-termini of both (trimmed) sequences are at upper left, with the Saliruv1_P12 beginning at residue 104, and the Halfgib5_P11 sequence starting at aa 30.

**Figure S5**. Structural comparison of PGDYG domains

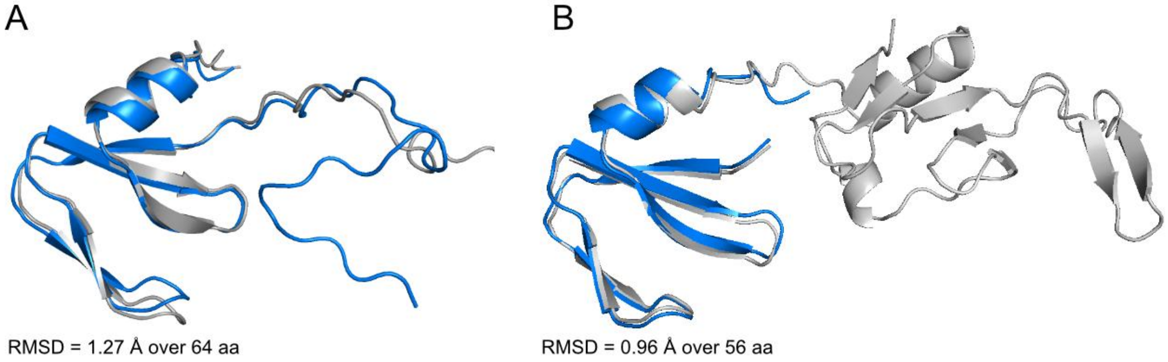


**Legend.** Panel A: alignment of predicted structures of Halfvol8_P21 (blue) and halovirus HJIV-1 gp15 (grey). The AlphaFold 3 predicted structures were aligned in PyMOL using the cealign tool. The PGDYG domains (PF14083) of both proteins align closely (RMSD=1.27 Å over 64 aa). The unstructured N-termini are at right, and the C-termini at upper left. Panel B: structural alignment of Halfvol8_P21 (blue) and Thoeris anti-defense Tad2 family protein WP_081009421 (grey) of *Megasphaera elsdenii*, having the N-terminal PGDYG domain fused to a C-terminal Tad2 domain. The PGDYG domains are also closely similar (RMSD=0.96 Å over 56 aa). For clarity, the unstructured N-termini (as seen in A) have been removed so that Halfvol8_P21 begins at aa 25 and WP_081009421 begins at aa 9.

**Table S1.** TYGS results for host strains without a published species name

| Genus | Strain | Accession | Contigs | Best match | ddh(d4) | Assigned species |
|---|---|---|---|---|---|---|
| *Haloferax* | AS1 | SPSA00000000 | 3 | *Hfx. alexandrinum*<br>*Hfx. lucentense*<br>*Hfx. volcanii* | 89.9%<br>88.9%<br>81.7% | *Hfx. volcanii* |
| *Haloferax* | ATB1 | JPES01000000 | 120 | *Hfx. massiliense* | 58.8% | - |
| *Haloferax* | Atlit-4N | PSYY01000000 | 142 | *Hfx. gibbonsii* | 90.3% | *Hfx. gibbonsii* |
| *Haloferax* | Atlit-12N | PSYW01000000 | 104 | *Hfx. volcanii* | 47.3% | - |
| *Haloferax* | Atlit-47N | PSYS01000000 | 116 | *Hfx. alexandrinum*<br>*Hfx. lucentense*<br>*Hfx. volcanii* | 90.0%<br>89.9%<br>81.8% | *Hfx. volcanii* |
| *Haloferax* | s1 | JBZRPK010000000 | 732 | *Hfx. mediterranei* | 91.9% | *Hfx. mediterranei* |
| *Haloferax* | DFSO60 | JBKIII000000000 | 8 | *Hfx. namakaokahaiae* | 30.4% | - |
| *Haloferax* | Q22 | LOEP01000000 | 56 | *Hfx. gibbonsii* | 54.8% | - |
| *Salinigranum* | DT28 | JBHTAO010000000 | 5 | *S. marinum* | 26.4% | - |

**Legend.** For each of the analyzed strains, the master accession and number of contigs is given. Also, the best-matching type strain with its dDDH(d4) value (digital DNA-DNA hybridization according to formula d4). For this formula, only genome regions that are shared between the analyzed strains are evaluated while strain-specific regions are not considered. A cutoff value of 70% is applied, as is recommended (Meier-Kolthoff *et al.*, 2022). If multiple best matches are given, these are type strains which, according to current taxonomic interpretation, belong to the same species.

**Table S2.** Updated annotation of Halfvol2

| serial | locus tag | length | year | TMHMM 2.0 | operon | protein name | publication |
| --- | --- | --- | --- | --- | --- | --- | --- |
| P01 | HVO_0361B | 34 | 2026 | - | O5H | small CPxCG-related zinc finger protein | this study |
| P02 | HVO_0362 | 200 | 2010 | - | O5I | SWIM zinc finger domain protein | (Hartman *et al.*, 2010) |
| P03 | HVO_0362A | 63 | 2026 | - | O5J | uncharacterized protein | this study |
| P04 | HVO_0364 | 150 | 2010 | - | O5K | uncharacterized protein | (Hartman *et al.*, 2010) |
| P05 | HVO_0363 | 46 | 2010 | TM1/N-term | O1J | TM1-N type transmembrane protein | (Hartman *et al.*, 2010) |
| P06 | HVO_0365 | 66 | 2010 | TM1/middle | O1I | TM1-M type transmembrane protein | (Hartman *et al.*, 2010) |
| P07 | HVO_0366 | 128 | 2010 | TM1/C-term | O1H | TM1-C type transmembrane protein | (Hartman *et al.*, 2010) |
| P08 | HVO_0367 | 140 | 2010 | TM1/C-term | O1G | TM1-C type transmembrane protein | (Hartman *et al.*, 2010) |
| P09 | HVO_0368 | 188 | 2010 | no | O1F | TM1-C type transmembrane protein | (Hartman *et al.*, 2010) |
| P10 | HVO_0369 | 51 | 2010 | - | O1E | uncharacterized protein | (Hartman *et al.*, 2010) |
| P11 | HVO_0370 | 162 | 2010 | - | O1D | SJR fold protein group C | (Hartman *et al.*, 2010) |
| P12 | HVO_0371 | 146 | 2010 | - | O1C | SJR fold protein group N | (Hartman *et al.*, 2010) |
| P13 | HVO_0372 | 168 | 2010 | - | O1B | major capsid protein | (Hartman *et al.*, 2010) |
| P14 | HVO_0373 | 65 | 2010 | TM1/middle | O1A | TM1-M type transmembrane protein | (Hartman *et al.*, 2010) |
| P15 | HVO_0374 | 60 | 2010 | - | O2A | uncharacterized protein | (Hartman *et al.*, 2010) |
| P16 | HVO_0375 | 153 | 2010 | - | O2B | small CPxCG-related zinc finger protein | (Hartman *et al.*, 2010) |
| P17 | HVO_0376 | 146 | 2010 | - | O2C | uncharacterized protein | (Hartman *et al.*, 2010) |
| P18 | HVO_0377 | 206 | 2010 | - | O2D | putative packaging ATPase | (Hartman *et al.*, 2010) |
| P19 | HVO_0378 | 74 | 2010 | - | O2E | uncharacterized protein | (Hartman *et al.*, 2010) |
| P20 | HVO_0378A | 48 | 2026 | TM1/middle | O2F | TM1-M type transmembrane protein | this study |
| P21 | HVO_0379 | 194 | 2010 | - | “O3” | XerC/D-like integrase | (Hartman *et al.*, 2010) |
| P22 | HVO_0379C | 105 | 2023 | TM3 | O4F | TM3 type transmembrane protein | (Gelsinger *et al.*, 2020) |
| P23 | HVO_0379A | 171 | 2015 | TM1/C-term | O4E | TM1-C type transmembrane protein | (Babski *et al.*, 2016) |
| P24 | HVO_0379B | 199 | 2015 | - | O4D | uncharacterized protein | Babski *et al.*, 2016) |
| P25 | HVO_0379D | 28 | 2026 | - | O4C | uncharacterized protein | this study |
| P26 | HVO_0379E | 86 | 2026 | - | O4B | uncharacterized protein | this study |
| P27 | HVO_0380 | 71 | 2010 | - | O4A | uncharacterized protein | (Hartman *et al.*, 2010) |

| | | | | | | | |
|---|---|---:|---|---|---|---|---|
| P28 | HVO_0381 | 61 | 2010 | - | O5A | CopG domain protein | (Hartman *et al.*, 2010) |
| P29 | HVO_0381A | 36 | 2026 | - | O5B | uncharacterized protein | this study |
| P30 | HVO_0382 | 77 | 2010 | - | O5C | DUF7389 domain protein | (Hartman *et al.*, 2010) |
| P31 | HVO_0383 | 63 | 2010 | - | O5D | HTH domain protein | (Hartman *et al.*, 2010) |
| P32 | HVO_0384 | 56 | 2010 | - | O5E | uncharacterized protein | (Hartman *et al.*, 2010) |
| P33 | HVO_0385 | 333 | 2010 | - | O5F | XerC/D-like integrase | (Hartman *et al.*, 2010) |
| P34 | HVO_0385B + HVO_0361A | 82 | 2026 | - | O5G | *attP*-related protein | this study |

**Legend.** The 34 proteins encoded on Halfvol2 are listed, along with their length, the year of first annotation, the TMHMM 2.0 prediction, the corresponding operon, the protein name, and the publication in which the gene is described or in the context of which the gene was annotated. For operons, the $1^{st}$ gene is tagged A, the $2^{nd}$ B etc. The *attP*-related protein is split in the provirus state, the N-terminal part being HVO_0385B, the C-terminal part HVO_0361A.

**Table S3.** Similarity groups of provirus proteins

| Group serial | Halfvol2 lead | other lead | grpA | grpB | grpE | grpC | grpD | DHIV1 | TM | comment |
|---|---|---|---|---|---|---|---|---|---|---|
| S01 | HVO_0361B | - | 14 | 1 | 1 | 0 | 0 | 0 | noTM | - |
| S02 | - | Halfgib5_P01 | 0 | 0 | 0 | 7 | 0 | 0 | noTM | - |
| S03 | - | Halfgib5_P02 | 0 | 0 | 0 | 7 | 3 | 0 | noTM | - |
| S04 | - | Halfgib5_P03 | 0 | 0 | 0 | 7 | 0 | 0 | noTM | - |
| S05 | - | Hmbov1_P02 | 0 | 0 | 0 | 0 | 3 | 0 | noTM | - |
| S06 | - | Hmbov1_P05 | 0 | 0 | 0 | 0 | 2 | 0 | 1 TM; N-term | - |
| S07 | HVO_0362 | - | 14 | 1 | 1 | 0 | 0 | 1 | noTM | - |
| S08 | HVO_0362A | - | 14 | 0 | 1 | 0 | 0 | 0 | noTM | low stringency group |
| S09 | HVO_0364 | - | 14 | 1 | 1 | 0 | 0 | 0 | noTM | - |
| S10 | - | Halfgib2_P05 | 2 | 0 | 0 | 0 | 0 | 0 | noTM | - |
| S11 | HVO_0363 | - | 10 | 1 | 1 | 0 | 0 | 0 | 1 TM; N-term | - |
| S12 | - | Halfvol10_P05 | 2 | 0 | 0 | 0 | 0 | 0 | noTM | - |
| S13 | - | Halfgib2_P07 | 4 | 0 | 0 | 6 | 1 | 0 | probably noTM | hydrophobic region exceeds TM threshold in 3 of 10 proteins |
| S14 | HVO_0365 | - | 10 | 1 | 1 | 7 | 1 | 0 | 1 TM; middle | - |
| S15 | - | Halfgib4_P06 | 4 | 0 | 0 | 0 | 0 | 1 | 1 TM; N-term | - |
| S16 | HVO_0366 | - | 14 | 1 | 1 | 7 | 3 | 1 | 1 TM; C-term | - |
| S17 | - | Halfgib4_P08 | 3 | 0 | 0 | 0 | 0 | 0 | 1 TM; C-term | - |
| S18 | HVO_0367 | - | 11 | 0 | 0 | 0 | 0 | 0 | 1 TM; C-term | - |
| S19 | - | Halfgib4_P09 | 2 | 0 | 0 | 0 | 0 | 0 | noTM | C-term hydrophobic region below TM threshold |
| S20 | HVO_0368 | - | 14 | 1 | 1 | 7 | 3 | 1 | 1 TM; C-term | domain fission in a few proviruses; low stringency group |
| S21 | - | Halfmuv1_P10 | 2 | 0 | 0 | 0 | 0 | 0 | noTM | - |
| S22 | - | Halfgib5_P09 | 0 | 0 | 0 | 4 | 0 | 0 | noTM | - |
| S23 | - | Halfelv1_P08 | 0 | 0 | 0 | 2 | 0 | 0 | noTM | - |
| S24 | - | Halfgib5_P10 | 0 | 0 | 0 | 6 | 0 | 0 | noTM | - |
| S25 | - | Halfmuv1_P11 | 2 | 0 | 1 | 7 | 3 | 1 | noTM | two group members have a long N-terminal extension |

| | | | | | | | | | | |
|---|---|---|---|---|---|---|---|---|---|---|
| S26 | HVO_0369 | - | 9 | 0 | 0 | 0 | 0 | 0 | noTM | low stringency group |
| S27 | HVO_0370 | - | 12 | 0 | 0 | 0 | 0 | 0 | noTM | - |
| S28 | HVO_0371 | - | 14 | 1 | 0 | 7 | 3 | 0 | noTM | - |
| xfS29 | HVO_0372 | - | 14 | 1 | 1 | 7 | 3 | 1 | noTM | - |
| S30 | HVO_0373 | - | 14 | 0 | 0 | 7 | 3 | 0 | 1 TM; middle | - |
| S31 | - | Salinsv1_P15 | 0 | 1 | 1 | 0 | 0 | 1 | 1 TM; middle | - |
| S32 | HVO_0374 | - | 14 | 1 | 1 | 7 | 3 | 1 | probably noTM | hydrophobic region exceeds TM threshold (2 TM domains) in 2 of 27 proteins; low stringency group |
| S33 | HVO_0375 | - | 14 | 1 | 1 | 7 | 3 | 1 | noTM | - |
| S34 | HVO_0376 | - | 14 | 1 | 1 | 7 | 3 | 1 | noTM | - |
| S35 | HVO_0377 | - | 14 | 1 | 1 | 7 | 3 | 1 | noTM | - |
| S36 | HVO_0378 | - | 3 | 0 | 0 | 0 | 0 | 0 | noTM | - |
| S37 | - | Halfgib4_P20 | 7 | 0 | 0 | 0 | 0 | 0 | noTM | - |
| S38 | HVO_0378A | - | 4 | 0 | 0 | 0 | 0 | 0 | 1 TM; middle | - |
| S39 | - | Halfgib4_P21 | 3 | 0 | 0 | 0 | 0 | 0 | 1 TM | the TM covers nearly all of these very short proteins (30-32 aa) |
| S40 | - | Halfgib6_P20 | 0 | 0 | 0 | 4 | 0 | 0 | noTM | low stringency group |
| S41 | - | Halfvol7_P22 | 8 | 1 | 1 | 6 | 3 | 1 | noTM | - |
| S42 | HVO_0379 | - | 8 | 1 | 1 | 0 | 0 | 1 | noTM | - |
| S43 | HVO_0379C | - | 2 | 0 | 0 | 0 | 0 | 0 | 3 TM | multipass membrane protein (3 TM domain) |
| S44 | HVO_0379A | - | 2 | 0 | 0 | 0 | 0 | 0 | 1 TM; C-term | - |
| S45 | HVO_0379B | - | 2 | 0 | 0 | 0 | 0 | 0 | noTM | - |
| S46 | - | Halfvol6_P20 | 3 | 0 | 0 | 0 | 0 | 0 | noTM | - |
| S47 | - | Halfvol6_P21 | 3 | 0 | 0 | 0 | 0 | 0 | noTM | - |
| S48 | - | Halfvol6_P22 | 3 | 0 | 0 | 0 | 0 | 0 | noTM | - |
| S49 | - | Halfvol6_P23 | 6 | 0 | 0 | 0 | 0 | 0 | noTM | - |
| S50 | - | Halfvol6_P24 | 6 | 0 | 0 | 0 | 0 | 0 | 2 TM | multipass membrane protein (2 TM domain) |
| S51 | - | Halfasv1_P25 | 2 | 0 | 0 | 0 | 0 | 0 | noTM | - |
| S52 | HVO_0379D | - | 9 | 1 | 1 | 3 | 2 | 0 | noTM | - |
| S53 | HVO_0379E | - | 5 | 0 | 0 | 0 | 0 | 0 | noTM | - |

| | | | | | | | | | | |
|---|---|---|---|---|---|---|---|---|---|---|
| S54 | HVO_0380 | - | 6 | 0 | 0 | 4 | 1 | 0 | noTM | - |
| S55 | HVO_0381 | - | 14 | 1 | 1 | 7 | 3 | 0 | noTM | - |
| S56 | HVO_0381A | - | 14 | 0 | 0 | 0 | 0 | 0 | noTM | - |
| S57 | - | Salinsv1_P30 | 0 | 1 | 1 | 0 | 0 | 0 | noTM | - |
| S58 | - | Hmbov1_P21 | 0 | 0 | 0 | 0 | 3 | 0 | noTM | - |
| S59 | - | Halfvol5_P28 | 7 | 0 | 1 | 0 | 3 | 0 | noTM | - |
| S60 | HVO_0382 | - | 13 | 0 | 0 | 0 | 0 | 0 | noTM | - |
| S61 | - | Halfvol6_P29 | 5 | 0 | 0 | 0 | 0 | 0 | noTM | - |
| S62 | HVO_0383 | - | 6 | 0 | 0 | 0 | 0 | 0 | noTM | - |
| S63 | HVO_0384 | - | 5 | 0 | 0 | 0 | 0 | 0 | noTM | - |
| S64 | - | Halfgib5_P25 | 0 | 0 | 0 | 6 | 0 | 0 | noTM | low stringency group |
| S65 | HVO_0385 | - | 14 | 1 | 1 | 7 | 3 | 0 | noTM | - |
| S66 | HVO_0385B+<br>HVO_0361A | - | 12 | 0 | 0 | 0 | 0 | 0 | noTM | - |
| S67 | - | Halfgib2_P31+<br>Halfgib2_P00 | 2 | 0 | 0 | 0 | 0 | 0 | noTM | - |
| S68 | - | Halfgib5_P27+<br>Halfgib5_P00 | 0 | 0 | 0 | 7 | 0 | 0 | noTM | - |
| S69 | - | Hmbov1_P24+<br>Hmbov1_P00 | 0 | 0 | 0 | 0 | 3 | 0 | noTM | - |

**Legend.** General characteristics of the 69 similarity groups. Each group is represented by a lead protein. This is from Halfvol2 (Halfvol2 lead) if the group has a member from that provirus; or is from another of the proviruses (other lead). The representation in provirus groups (A, 14 members; B, 1 member; C, 7 members; D, 3 members; E, 1 member) and in DHIV-1 is given. There are 13 groups which are represented in DHIV-1 (“1”). Also, the transmembrane prediction results are provided (1 TM: proteins with one transmembrane domain; the relative position is indicated as N-term, C-term, or middle (central); 2 TM and 3 TM for proteins with multiple transmembrane domains; noTM for proteins lacking transmembrane predictions; probably noTM for proteins where hydrophobic regions are below the TM assignment threshold of TMHMM 2.0). For some groups, the comment column contains information on special cases.

**Table S4.** The *attP*-related provirus proteins

| Group | provirus set | split_pos | split codon | encoded amino acid |
|---|---|---|---|---|
| S66 | Halfvol2<br>Halfvol5<br>Halfvol6<br>Halfvol7<br>Halfgib4<br>Halfvol8<br>Halfmav1<br>Halfmuv1<br>Halfsuv1<br>Halfvol9<br>Halfvol10<br>Halfasv1 | 3/1 | - | - |
| S67 | Halfgib2 | 1/2 | A/TT | Ile |
| S67 | Halfmev1 | 1/2 | C/TA | Leu |
| S68 | Halfgib5<br>Halfgib6<br>Halfasv2<br>Halfgib3<br>Halfasv3<br>Halfasv4<br>Halfelv1 | 2/3 | CA/T | His |
| S69 | Hmbov1 | 2/3 | CA/T | His |
| S69 | Hmbov2<br>Hmruv1 | 2/3 | CA/C | His |
| singlet | Salinsv1 | 2/3 | CA/T | His |
| singlet | Saliruv1 | 2/3 | GA/C | Asp |

**Legend.** The complete *attP*-related proteins cluster into four groups (S66 to S69), with two proteins remaining singlet. For each group, the proviruses are listed, together with the split position, the split codon, and the encoded amino acid. If the split occurs between codons (3/1), there is no split codon and no encoded amino acid (indicated by dashes).

**Table S5.** Jelly-roll domain proteins of proviruses

| provirus | C | C group | N | N group |
|---|---|---|---|---|
| Halfvol2 (HVO_) | 0370 | S27 | 0371 | S28 |
| Halfvol5 | P12 | S27 | P13 | S28 |
| Halfvol6 | P12 | S27 | P13 | S28 |
| Halfvol7 | P12 | S27 | P13 | S28 |
| Halfgib4 | P12 | S27 | P13 | S28 |
| Halfvol8 | P13 | S27 | P14 | S28 |
| Halfmav1 | P13 | S27 | P14 | S28 |
| Halfsuv1 | P11 | S27 | P12 | S28 |
| Halfvol9 | P11 | S27 | P12 | S28 |
| Halfvol10 | P11 | S27 | P12 | S28 |
| Halfasv1 | P12 | S27 | P13 | S28 |
| Halfmuv1 | P11 | S25 | P12 | S28 |
| Halfgib2 | P12 | S27 | P13 | S28 |
| Halfmev1 | P13 | S25 | P14 | S28 |
| Salinsv1 | P12 | singlet | P13 | S28 |
| Saliruv1 | P12/C | S25 | P12/N | S25 |
| Halfgib5 | P11 | S25 | P12 | S28 |
| Halfgib6 | P12 | S25 | P13 | S28 |
| Halfasv2 | P11 | S25 | P12 | S28 |
| Halfgib3 | P11 | S25 | P12 | S28 |
| Halfasv3 | P11 | S25 | P12 | S28 |
| Halfasv4 | P11 | S25 | P12 | S28 |
| Halfelv1 | P10 | S25 | P11 | S28 |
| Hmbov1 | P08 | S25 | P09 | S28 |
| Hmbov2 | P11 | S25 | P12 | S28 |
| Hmruv1 | P09 | S25 | P10 | S28 |
| DHIV1 | P21/C | S25 | P21/N | S25 |

**Legend.** All proviruses have two SJR domains besides that of the MCP. Two proteins contain a fusion of two SJR domains, Saliruv1_P12 and DHIV1_P21 (red font). All proviruses except Saliruv1 have a member in similarity group S28, and this is considered the equivalent to the N-terminal part of the domain-fused SJR proteins. Some proviruses have a sequence which is similar enough to the C-terminal region of the domain-fused SJR proteins to belong to the same similarity group (S25; blue font). The other proviruses have a member in group S27, which is considered the equivalent to the C-terminal part of the domain-fused SJR proteins. One provirus (Salinsv1) has an equivalent to the C-terminal part of the domain-fused SJR which is too distant to be clustered into a similarity group and thus remained singlet.

**Table S6.** Tetramer frequencies in provirus genomes

| Name | Accession | Group | GATC (#) | Z-score | Clustered | Dispersed | CTAG (#) | Z-score | Clustered | Dispersed |
|---|---|---|---|---|---|---|---|---|---|---|
| Halfasv1 | JPES01000108 | A | 2 | -14.9 | + | | 3 | -4.6 | | |
| Halfgib2 | OZ458324 | A | 21 | -9.4 | | + | 4 | -4.3 | + | |
| Halfgib4 | OZ458325 | A | 7 | -12.5 | | | 7 | -3.7 | | + |
| Halfmav1 | LOPW02000004 | A | 2 | -14.5 | + | | 5 | -4.3 | | + |
| Halfmev1 | JBZRPK010000676 | A | 2 | -15.6 | + | | 6 | -4.6 | + | |
| Halfmuv1 | AOLN01000011 | A | 2 | -15.9 | + | | 9 | -3.0 | + | |
| Halfsuv1 | BMCI01000002 | A | 2 | -15.0 | | + | 3 | -5.1 | | + |
| Halfvol2 | CP001956 | A | 12 | -14.1 | + | | 8 | -3.7 | | + |
| Halfvol5 | CP191799 | A | 14 | -13.8 | + | | 5 | -4.2 | | + |
| Halfvol6 | OZ458303 | A | 10 | -14.1 | + | | 4 | -5.0 | | + |
| Halfvol7 | OZ458322 | A | 5 | -14.3 | + | | 7 | -4.5 | + | |
| Halfvol8 | VMTR01000131, 159, 271 | A | 5 | -15.0 | + | | 4 | -5.8 | | + |
| Halfvol9 | PSYS01000001 | A | 10 | -13.5 | + | | 3 | -5.9 | | + |
| Halfvol10 | SPSA01000001 | A | 13 | -12.1 | + | | 9 | -4.9 | | + |
| Salinsv1 | JBHTAO010000001 | B | 93 | -0.75 | | + | 8 | -3.8 | | + |
| Halfasv2 | PSYW01000001 | C | 47 | -4.6 | | + | 4 | -5.8 | + | |
| Halfasv3 | JBKIII010000001 | C | 43 | -6.9 | | + | 5 | -5.3 | + | |
| Halfasv4 | LOEP01000016 | C | 48 | -5.7 | | + | 11 | -2.5 | + | |
| Halfelv1 | AOLK01000011 | C | 12 | -12.1 | + | | 18 | -2.3 | + | |
| Halfgib3 | OZ458324 (2) | C | 37 | -7.7 | | + | 9 | -5.1 | + | |
| Halfgib5 | NZ_CP011947 | C | 44 | -6.8 | | + | 16 | -2.2 | + | |
| Halfgib6 | PSYY01000001 | C | 44 | -7.1 | | + | 11 | -2.7 | + | |
| Hmbov1 | JAXCMF010000028 | D | 50 | -8.1 | | + | 9 | -4.1 | | |
| Hmbov2 | RZHH01000002 | D | 44 | -6.5 | | + | 16 | -4.2 | | + |
| Hmruv1 | FOYT01000001 | D | 40 | -5.1 | | + | 18 | -3.6 | + | |
| Saliruv1 | NZ_CP026309 | E | 39 | -9.2 | | + | 19 | -1.7 | | + |
| DHIV1 | PQ827550 | - | 39 | -5.8 | | + | 2 | -3.9 | | |

**Legend.** Name; provirus or virus name. Group; provirus groups, see main text and Figs. 1 and 2. GATC and CTAG; the number of each tetramer motif is shown for each virus. Tetramer frequencies and Z-scores were calculated at http://gscompare.ehu.eus/tools/oligo_frequencies/index.php. Pink shading indicates low numbers (≤10) of GATC or CTAG sites per virus genome. Clustered; the GATC or CTAG sites are found clustered within the two major variable gene regions either side of the central core operons. Dispersed; the GATC or CTAG sites are found dispersed throughout the length of the virus genome.

**Suppl. Text S1**: assembly of Halfvol8

Halfvol8 was assembled from 4 overlapping GenBank contigs (accessions VMTR01000131, VMTR01000159, VMTR01000271 and VMTR01000276), and sequencing reads (SRR9831208) from the same project (PRJNA493966) were also downloaded from the SRA database to assist in confirming the contig overlaps. Although the contigs were readily able to be joined and the full provirus sequence assembled, the mapping of reads gave unexpectedly poor results. Very few reads mapped to Halfvol8, giving a patchy and exceedingly low read coverage (~1.4), compared to the adjacent genome sequence (coverage, 208). The great majority of reads overlapping the provirus termini represented the host genome sequence without a provirus insertion, i.e. they joined the left and right border. It suggests the strain being sequenced had largely eliminated this provirus or was subject to a recent infection.

**Suppl. Text S2**: TYGS analysis for whole-genome taxonomic analysis of provirus host strains

Whole-genome taxonomic analysis using TYGS, the Type (Strain) Genome Server, (Meier-Kolthoff *et al.*, 2022) was performed for each of the nine host strains which, at the start of this analysis, had not been assigned to a species (*Haloferax* strains AS1, ATB1, Atlit-4N, Atlit-12N, Atlit-47N, s1, DFSO60, Q22; *Salinigranum* strain DT28 (GCM10025319)). All these host strains are represented by whole-genome shotgun (WGS) sequences. A search of the Nucleotide database at the NCBI website (https://www.ncbi.nlm.nih.gov) for the master accession (terminating 00000) was performed. Clicking on the accession series in the WGS field leads to “Contigs”. Clicking the adjacent “Download” tab allows to select the nucleotide sequences in FastA format (.fsa_nt). These were downloaded and used as input file for a whole-genome taxonomic analysis at TYGS server (https://tygs.dmsz.de). The results are reported in Suppl. Table S1.

**Suppl. Text S3**: Detailed annotation of all proviruses

For Halfvol2, the initial annotation was based on the original genome annotation (Hartman *et al.*, 2010), regular enhancement (Pfeiffer and Oesterhelt, 2015), a large-scale search for missing gene calls upon genome-wide transcription start site analysis (Babski *et al.*, 2016), comprehensive analysis of the regular proteome during the arcPP project (Schulze *et al.*, 2020) and for the small proteome (Hadjeras *et al.*, 2023), riboseq analysis (Gelsinger *et al.*, 2020; Hadjeras *et al.*, 2023) and further detailed analysis (Pfeiffer and Dyall-Smith, 2021).

For the other proviruses, initial gene assignments were those associated with the corresponding GenBank entries. In cases where no annotations were provided, genes were first assigned using the 'annotate from' tool within Geneious Prime and a database of previously annotated proviruses. BLAST searches querying the Genbank databases were then used to confirm existing genes and revise the annotation of regions without genes.

Provirus genomes were compiled into a searchable DNA sequence database. Additionally, a searchable protein database was compiled which contained each of the encoded proteins from all proviruses and from virus DHIV-1. All annotated proteins from Halfvol2 were compared using BLASTp against the provirus protein database, and by tBLASTn against the (pro)viral genome sequences (threshold: E-value $\leq 10^{-4}$ for both comparisons). Hits by tBLASTn which were not associated with a BLASTp hit indicated a missing gene call, which was then resolved. Subsequently, proteins from the other proviruses which were only distantly related to those from Halfvol2 (typically <45% seq_id) were also subjected to this analysis. Following this, each provirus was examined for unique proteins, i.e. protein which were not yet covered by the above analyses, and these were subjected to BLASTp and tBLASTn searches against the searchable protein and genome databases. In some cases, annotated ORFs were rejected because they overlapped newly predicted ORFs or because the gene was found to be disrupted in closely related proviruses. The detailed annotation process resulted in a considerably improved and consistent gene annotation of Halfvol2 and the other proviruses (see Table S2).

**Suppl. Text S4**: Clustering of proteins into similarity groups

Once all provirus genomes were consistently annotated, the encoded proteins were grouped using BLASTp with an E-value threshold of $\leq 10^{-4}$. First, the proteins from Halfvol2 were used as queries and homologs (close and distant) were assigned to the same similarity group. Distant homologs (typically <45% seq_id) were then used for BLASTp searches to eventually identify additional distantly related proteins, and this process was applied iteratively until no additional proteins (group members) were detected. For each provirus, one after the other, the remaining uncharacterized proteins were subjected to the same analysis to establish additional protein groups. The remaining proteins which lacked BLASTp matches were recorded as singlets (i.e. provirus-specific proteins).

Once the protein groups had been established at regular stringency, more sensitive BLASTp searches using a relaxed threshold (E-value $\leq 0.1$) revealed a few of the singlet proteins belonged to existing similarity groups and a few group pairs to contain distantly related members, so that they could be merged.

Finally, HMMer analysis (HMMer package, (Eddy, 2009)) was applied to all groups. Profiles were generated with hmmbuild from MAFFT protein alignments and the resulting profiles were compared against the set of protein sequences using hmmsearch (E-value ≤ 10-4), but no additional relations were detected.

All groups were brought into a consecutive order and were named from S01 to S69 (see Suppl. Table S3 and main text).

The groups were checked by computation of a multiple sequence alignment, using MAFFT. Nearly all groups resulted in full-length sequence alignments with several completely conserved residues. A few groups contained issues, e.g. highly divergent sequences, aberrantly short sequences, or a domain fission. For such groups, additional alignments, avoiding complications, were also computed.

The following groups had complications:

**Group S07**: (a) DHIV1_P02 has a long C-term extension; (b) some proviruses have a long version with an internal insertion (Halfvol2, Halfvol5, Halfvol6, Halfvol9, Halfmav1); the others lack the insertion.

**Group S08**: the proteins from Salinsv1 and Saliruv1 are only distantly related.

**Group S20**: (a) sequences are very distantly related, so that they were assigned to three subgroups which represent complete (regular) sequences; (b) a set of proviruses is affected by domain fission; for these, two subgroups exist, one for the longer part (C-terminal) and one for short proteins corresponding to the N-terminal region of the regular sequences; (c) three proteins are only distantly related to the sequences in the subgroups (from Saliruv1, Salinsv1 and DHIV-1).

**Group S25:** the proteins from Saliruv1 and DHIV-1 have a long N-terminal extension compared to the other group members.

**Group S26**: the proteins from Halfvol5 and Halfvol6 are only distantly related.

**Group S32**: the proteins are very highly conserved, except for DHIV1_P18 which is only moderately related.

**Group S41**: the protein is split into two short fragments in Halfgib4 and Halfsuv1.

**Group S52**: the protein from Halfvol2 is much shorter at the N-terminus than the other group members.

**Group S55**: Hmbov2 has two paralogs of which one is quite short.

#### **Suppl. Text S5**: *attP*-related proteins

Many haloviruses have a circular genome, which is linearized upon integration into the genome as a provirus. In this case, the provirus has an attachment site (*attP*), which matches to a corresponding attachment site (*attB*) in the host genome. In the paper which first described Halfvol2 (Dyall-Smith *et al.*, 2021), it was also described that many of the proviruses contain a potential gene which traverses the *attP* site and thus is split in the provirus state but would become a regular protein-coding gene upon provirus activation, which is associated with genome circularization. We refer to the encoded protein as being “*attP*-related”. Such an *attP*-related protein is encoded in all of the proviruses which have been analyzed. They fall into several similarity groups (groups S66 to S69; there are, in addition, two singlets), with closely related proviruses also having a similar *attP*-related protein.

The split can occur between codons, or within a codon. Similar *attP*-related proteins behave identically with respect to where in the codon the split occurs, but overall, all three possibilities were encountered ((see Suppl. Table S4). In many (but not all) cases, the split codon is the same.

Specifically, (a) in proviruses having *attP*-related proteins of group S66, the split occurs between codons (3/1). (b) For *attP*-related proteins of group S67, the split occurs between the $1^{st}$ and $2^{nd}$ base of the codon (1/2). The two proviruses with this configuration have distinct codons, encoding a distinct amino acid. (c) All proviruses having *attP*-related proteins of group S68 have the split between the $2^{nd}$ and $3^{rd}$ base of the codon (2/3), the split codon and encoded amino acid being identical. (d) Proviruses having *attP*-related proteins of group S69 also have the split between the $2^{nd}$ and $3^{rd}$ base of the codon, but their toggle base differs. Nevertheless, the same amino acid is encoded. (e) The proviruses from the genus *Salinigranum* also have the split between the $2^{nd}$ and $3^{rd}$ base of the codon, but have distinct codons, encoding a distinct amino acid.

#### **Suppl. Text S6**: Transmembrane domains

Initially, the transmembrane detection tool deepTMHMM (Hallgren *et al.*, 2022) was applied. An advantage of this tool, compared to the previous prediction program TMHMM 2.0, is the capability to distinguish between signal sequences and N-terminal transmembrane domains. This, however, turned out to be disadvantageous for analysis of proviral proteins which are unlikely to be extracellularly secreted, and which may suffer from atypical hydrophobicity patterns. In many cases, closely related proviral sequences had inconsistent deepTMHMM assignments as having a signal sequence or a transmembrane domain.

We then systematically subjected all sequences of a similarity group to TMHMM 2.0 analysis (Krogh et al., 2001). In most cases, the same assignment was made for all proteins. In some cases, only a subset of the sequences exceeded the threshold for a TM assignment, while the others had a hydrophobic region which, however, stayed below the threshold. Typically, the great majority of the group members had one assignment, and a minority deviated, and these were considered false assignments. In only few cases was it difficult to reach a consensus decision.

Only two groups had proteins with more than one transmembrane domain (TM2; TM3). Single transmembrane domains are typically either N-terminal (TM1/N) or C-terminal (TM1/C). Some groups contained the transmembrane domain in the middle (centre; TM1/M). One group contains exceedingly short proteins which have a transmembrane prediction that covers nearly all of the sequence (TM1).

Once all similarity groups were processed, the singlet proteins were then subjected to TMHMM analysis. Some of the singlets have many predicted transmembrane domains (15 TM2 proteins, one each of TM3, TM4, TM6 and TM8).

**Suppl. Text** S7: Details on anti-defense protein candidates in group S37

The top match in the anti-crisprdb database was to AcrIIA7 of *Megasphaera* elsdenii (WP_081009421.1; RefSeq AZ49_RS12035; missing gene call between AZ49_08990 and AZ49_09005 in CP009240; in anti-crisprdb-v3 referred to as WP_081354084.1, which lacks ca 27 aa compared to WP_081009421.1, due to start codon assignment discrepancies). In its C-terminal region (from pos 64 onwards), *Megasphaera elsdenii* AcrIIA7 has a defense-related domain (Tad2, InterPro IPR021361, PFAM PF11195). This domain, which is directly connected to interference with anti-virus-defense, is fused to an N-terminal PGDYG domain (PF14083) which is of unknown function. The match to the S37 group proteins is to this uncharacterized N-terminal domain.

*Phocaeicola dorei* AcrIIA7 has been characterized (Lee and Park, 2026). This also has a Tad2 domain in its C-terminal region but is unrelated to *Megasphaera elsdenii* AcrIIA7 in the N-terminal region. *Phocaeicola dorei* AcrIIA7 is an anti-CRISPR system protein that acts by binding trans-activating CRISPR RNA (tracrRNA). A close homolog of *Phocaeicola dorei* AcrIIA7, sharing the Tad2 domain, was shown to interfere with defense systems CBASS and Thoeris by binding of signalling molecules (Li et al., 2024). It could be confirmed that *Phocaeicola dorei* AcrIIA7 binds the same molecules and thus, in addition to interfere with CRISPR Cas9, probably also interferes with CBASS and Thoeris (Lee and Park, 2026).

The presence of PGDYG-domains on AcrIIA7 family proteins has been previously described by (Sahakyan et al., 2023), who noted a structural link between the PGDYG domain and the N-terminal domain of a HNH endonuclease, but the role of PGDYG domain remains to be determined.

Protein group S37 had peculiar BLASTp matches to the NCBI refseq viruses (see Suppl. Text S8 for this type of analysis). Many close homologs were identified by BLASTp, but most of them were not from archaeal viruses but from bacteriophages. BLASTp hits 2 to 9 are to bacteriophage proteins with diverse hosts, starting with AU086_gp26 (44% sequence identity), up to F431_gp05 (35% sequence identity) (hosts: *Enterococcus*, *Staphyloccoccus*, *Lactococcus*, *Clostridium*).

The top hit was to a protein from a haloarchaeal virus (HJIV1gp15, 64% sequence id, see below). There were two distant hits to proteins from *Haloarcula hispanica* viruses SH1 (YP_271866.1) and PH1 (K745_gp08).

HJIV1 is the short name for Haloterrigena jeotgali icosahedral virus 1 (GenBank:OP374081), a virus that exists as an episomal plasmid in its host (GenBank:CP031302; GenBank:CP101876). This host is type strain A29, initially named *Haloterrigena jeotgali* (Roh *et al.*, 2009; Cha *et al.*, 2015; Xiong *et al.*, 2019). This is now known as *Natrinema thermotolerans* (de la Haba et al., 2021).

**Suppl. Text S8**: Comparison to the PHROG and ncbi_refseq_virus databases

For PHROG (Prokaryotic Virus Remote Homologous Groups) analysis, all PHROG sequences were downloaded (https://phrogs.lmge.uca.fr; (Terzian et al., 2021); accessed September 2026). The sequences were compiled into a single protein sequence database and prepared for BLASTp comparisons.

For analysis of the NCBI refseq virus sequences, these were downloaded (https://ftp.ncbi.nlm.nih.gov/refseq/release/viral; (Goldfarb et al., 2025); accessed October 2026)) and prepared for BLASTp comparisons. The sequences from each similarity group were compared to the PHROG and NCBI_virus databases. BLASTp result blocks which returned “No hits found” were removed by a text editor macro. The results were then inspected for occurrence of BLASTp hits, with only significant hits retained (e.g. BLASTp hits with aberrant composition were skipped).

Once all groups had been processed, the complete set of singlets (provirus-specific proteins) were subjected to an equivalent analysis. Positive results which were not yet covered by other analyses (e.g. InterProScan) were considered for annotation.
